# Proteolytic control of replication initiation is essential in the absence of UvrD helicase activity

**DOI:** 10.64898/2026.12.21.775718

**Authors:** Hidayet Putun, Peter Chien

## Abstract

Regulated proteolysis is essential for maintaining genomic integrity in bacteria and the Lon protease has long been implicated in DNA damage tolerance in gamma-proteobacteria. In *Caulobacter crescentus*, an alpha-proteobacteria, cells lacking Lon are sensitive to multiple DNA-damaging agents and a synthetic lethal interaction exists between *lon* and the helicase *uvrD*, suggesting that Lon also plays a major role in DNA damage tolerance in *Caulobacter* as well. Here, we test that hypothesis and find that *Caulobacter* lacking Lon are not sensitive to nonchemical DNA damage. We further show that the synthetic lethality between *lon* and *uvrD* arises from the stabilization of the replication initiator DnaA in Δ*lon* cells rather than reflecting a general sensitivity to DNA damage. We find suppressor mutations of synthetic lethality in the RecA-loading complex components RecO and RecR, which supports a need for loading/unloading of factors for proper replication restart and repair. Finally, we directly test the model wherein replication overinitiation drives lethality by stabilizing the replication inhibitor CtrA and find that it suppresses the Δ*lon*Δ*uvrD* phenotype. Together, our work supports a model in which Lon controls replication fidelity by degrading DnaA, while UvrD manages the downstream consequences of fork stress, making their combined loss lethal in *Caulobacter*. In addition to this mechanistic insight, our work also shows that Lon is not a universal determinant of DNA damage tolerance.

**SIGNIFICANCE:** All cells must copy their DNA accurately and only at the right time. Bacteria use dedicated proteases to destroy regulatory proteins on schedule, and the Lon protease has long been viewed as a general guardian against DNA damage. Studying the bacterium *Caulobacter crescentus*, we tested this idea and found that it is incomplete. Lon protects the genome not by responding to DNA lesions or acting as a general defense against DNA damage, but by degrading the replication initiator DnaA to prevent cells from starting replication too often. When Lon is absent, excess DnaA triggers over-replication, and cells then depend on the helicase UvrD to cope with the resulting damage; losing both is lethal. Our work redefines Lon’s protective role and shows it is not a universal determinant of DNA-damage tolerance across bacteria.

## INTRODUCTION

Bacteria employ multiple layers of regulation, including proteolysis, to tightly control DNA replication and cell division proteins^1^. *Caulobacter crescentus* (*Caulobacter*), a gram negative α-proteobacterium, undergoes asymmetric cell division that requires highly regulated proteolytic degradation of master regulators of cell cycle by proteases in the family of ATPases associated with diverse cellular activities (AAA+) ^2,3^. Among these, Lon protease is conserved in all domains of life and has emerged as a key regulator of both cell cycle progression and DNA maintenance^4,5^.

Proper cell cycle progression is ensured by the coordinated occurrence of DNA replication and cell division^6^. Because replication errors threaten genome integrity^7^, bacteria tightly control replication initiation by the activity of the initiator proteins^8,9^. In bacteria, ATP-bound replication initiator DnaA recognizes consensus DnaA boxes at the origin of replication and forms homo-oligomers^10,11^. This binding event is followed by DNA unwinding activity of DnaA, assembly of replicative helicases, and further recruitment of replisome machinery^12–14^. Both the sequence and structural organization of DnaA are highly conserved among bacteria which have evolved different mechanisms regulating DnaA activity to avoid replication overinitiation and fork stress^15^. In *Caulobacter crescentus*, proteolysis of DnaA is predominantly dependent on Lon protease and appears to be the primary determinant of the periodicity of the replication, which is restricted to occur once-per cell division^16–18^. Thus, Lon directly links proteolysis to the control of replication initiation.

Beyond initiation, cells must also manage challenges to ongoing replication. Replication fork stress arises when the replication machinery encounters DNA lesions caused by endogenous or exogenous sources^19,20^. Stalled or collapsed forks generate single-stranded DNA (ssDNA) which is subsequently coated with RecA, a DNA-dependent ATPase, resulting in the formation of nucleoprotein filaments^6^. In bacteria, RecBCD^21^ and RecFOR^22^ catalyze nucleation of RecA onto ssDNA, and the resulting filaments activate the SOS response by subsequently triggering transcription of damage-repair genes^23^. To avoid persistent RecA filaments and allow repair machinery to assemble onto DNA, RecA needs to be disengaged from DNA^24,25^, a process catalyzed by the UvrD helicase in *Escherichia coli (E. coli)*^26,27^. UvrD is essential for multiple DNA processes, including nucleotide excision repair (NER), mismatch repair (MMR), recombination, and replication^26,28^. Notably, in *E.* coli, UvrD activity has been shown to be important for the reversal of collapsed replication forks^24,28^. UvrD is conserved in *Caulobacter crescentus*^29^, where its disruption confers a mutator phenotype consistent with a role in MMR^30^. While UvrD’s roles in RecA displacement and fork reversal have been characterized primarily in *E. coli*, its conservation in *Caulobacter* and mutator phenotype upon disruption suggest functional conservation.

Both Lon and UvrD therefore contribute to DNA maintenance, but through distinct mechanisms -Lon through proteolytic control of replication regulators, and UvrD through direct enzymatic action at stalled forks. Bacterial Lon has long been associated with regulating DNA processes and DNA damage response^31,32^. Consistent with compromised DNA maintenance, *Caulobacter lon* mutant displays pleiotropic phenotypes associated with cell cycle and stress response defects, including slower growth rate, elongated morphology, longer stalk length, sensitivity to DNA damaging drugs, and synthetic lethality with the loss of DNA repair proteins^33^. This led us to address how *Caulobacter* Lon-mediated proteolysis regulates DNA maintenance and explore when this regulation becomes indispensable.

A previous transposon sequencing analysis identified synthetic lethality between *lon* and *uvrD* in *Caulobacter crescentus*^33^, suggesting that these two pathways function in parallel to safeguard replication integrity. In this study, we investigate the genetic and mechanistic basis of this synthetic lethality. We find that Δ*lon* strains are not universally sensitive to DNA damage and that the synthetic lethality of Δ*lon*Δ*uvrD* can be suppressed with mutations in RecA loading complexes. Genetic and overexpression studies implicate an excess of stabilized DnaA as the driver of the synthetic lethality of Δ*lon*Δ*uvrD*, which we confirm through manipulating unrelated replication regulators. Together, these results support a model in which stabilization of DnaA in the absence of Lon causes over-initiation of replication. The firing of additional replication forks coupled with decreased fork velocity^34^ leads to more frequent fork collapse in Δ*lon* cells that requires the fork-clearing role of UvrD. Hence, in the absence of both proteins, cells cannot tolerate the resulting unresolved replication stress.

## RESULTS

### Δ*lon* is synthetically lethal with Δ*uvrD* but not universally sensitive to DNA damage

A previously reported synthetic lethality screen using transposon sequencing revealed less transposon insertions in *uvrD* in the absence of *lon*^33^. To validate this observation, we attempted deletion of *uvrD* from wild type (WT) and Δ*lon* cells by transducing them with Δ*uvrD::gent^R^* phage (**Figure 1A**). Two days of growth on PYE agar supplemented with gentamicin yielded viable colonies of transduced wild type cells but not that of Δ*lon* cells (**Figure 1B)**. We further confirmed this phenotype by following growth of cell populations transduced with the Δ*uvrD::gent^R^* phage under gentamicin selection conditions (**Figure 1C**) and found that independent lines of wild type cells could readily be transduced with Δ*uvrD::gent^R^* (34/34 lines are growing at 72 hours) while Δ*lon* populations were generally unable to be transduced efficiently (2/34 lines are growing at 72 hours). As a control, we also transduced cells with a Δ*dksA::gent^R^* phage and only observed a small delay in growth due to the known slower growth of Δ*lon* but did not see the same synthetic lethality as with Δ*uvrD* (**Figure S1A**). Finally, we complemented Δ*lon* by expressing Lon from a xylose-inducible promoter on another part of the chromosome and found the synthetic lethality defect was rescued (**Figure S1B**). Together, these show that the Δ*lon*Δ*uvrD* synthetic lethality was specific and dependent on Lon.

**Figure 1.**
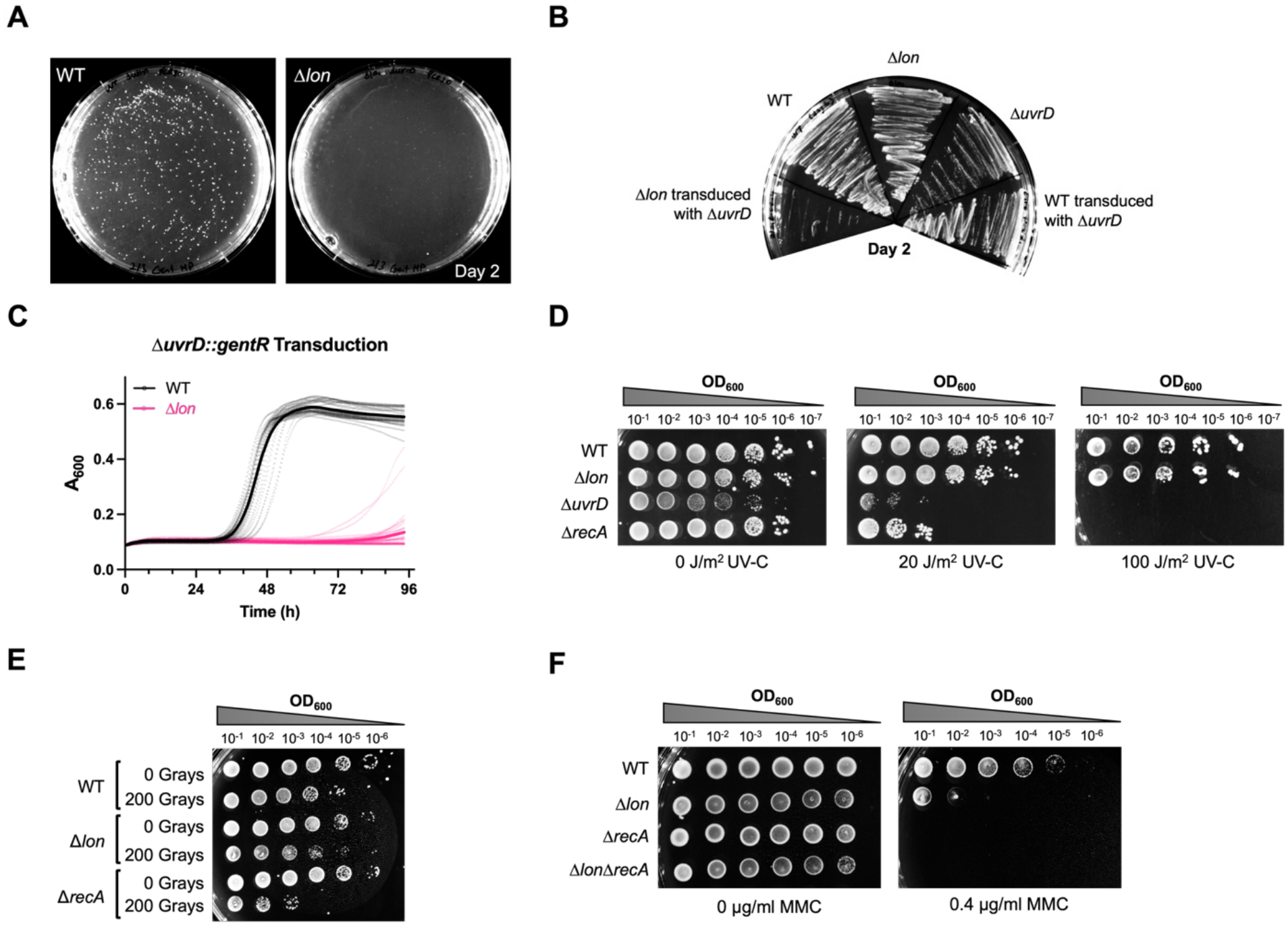
Loss of *lon* is synthetically lethal with loss of *uvrD* but does not broadly sensitize cells to DNA damage. **(A)** φCr30 phage transduction colonies of Δ*uvrD::gent^R^* into WT and Δ*lon* strains after two days of growth on gentamicin-containing PYE agar. **(B)** Streaking of colonies, which were selected from φCr30 phage transduction plates at day 2, on PYE-agar together with non-transduced controls. **(C)** Growth curves of WT and Δ*lon* cells in liquid PYE containing gentamicin after transduction with Δ*uvrD::gent^R^* φCr30 phage. Means of growth curves are shown in solid lines for each strain obtained from nine independent experiments (replicate data shown in reduced opacity). While 34/34 WT samples are growing (pass A_600_ of 0.13) at 72 hours, 2/34 Δ*lon* samples are growing at 72 hours and 8/34 Δ*lon* samples are growing at 88 hours. **(D)** Spot titration assays of WT, Δ*lon*, Δ*uvrD*, and Δ*recA* strains exposed to a single dose of UV-C (254 nm) on PYE-agar plates. **(E)** Spot titration assays of WT, Δ*lon*, and Δ*recA* strains exposed to 200 Grays of gamma radiation and plated on PYE agar. **(F)** Spot titration assays of WT, Δ*lon*, Δ*recA*, and Δ*lon*Δ*recA* strains on PYE-agar or PYE-agar supplemented with 0.4 µg/ml mitomycin C (MMC).

To identify the underlying cause of this synthetic lethality and the functions of Lon and UvrD which are necessary for this event, we explored known roles of each protein. We asked whether the helicase function of UvrD in lesion-directed nucleotide excision repair (NER) contributes to the lethality. We treated cells with Ultraviolet-C (UV-C) light to induce formation of pyrimidine dimers which are substrates of NER machinery. While Δ*uvrD* cells were highly sensitive to UV, as expected, Δ*lon* cells had similar viability like wild type cells even at higher dose where UV-sensitive Δ*uvrD* and Δ*recA* (control) cannot tolerate (**Figure 1D**). Therefore, it is unlikely that Lon and UvrD have a concerted function during NER that would not be tolerable in the absence of both proteins.

We further explored Δ*lon*’s sensitivity to direct DNA damage by testing them with gamma irradiation (**Figure 1E**). Consistent with the UV response, Δ*lon* was not differentially sensitive to ionizing radiation at a dose where Δ*recA* shows a significant growth defect. However, Δ*lon* is sensitive to chemically induced DNA damage by mitomycin C, as reported previously ^33^ (**Figure 1F**). This suggests that Δ*lon* cells are not universally sensitive to all DNA damage and contradicts with the accepted model for Lon’s general role in the DNA damage response in gammaproteobacteria. Moreover, the ability of Δ*lon* to tolerate mutations like *recA* deletion under normal growth on PYE-agar (**Figure 1F**) suggests that the incompatibility of Δ*lon* with Δ*uvrD* is not a general response to SOS-inducing mutations but more of a UvrD-specific response.

### Mutations in RecA-loading complex RecOR suppress the synthetic lethality by reducing RecA-ssDNA filament burden

To identify the genetic interaction between *lon* and *uvrD,* we collected spontaneous suppressors of Δ*lon*Δ*uvrD* by incubating cells longer after the Δ*uvrD* transduction (**Figure S2A**). Since both Δ*lon* and Δ*uvrD* are known to have high mutagenesis rate, many suppressor colonies appeared after three days of growth. These suppressor colonies were viable when streaked on PYE agar (**Figure S2B**) as opposed to the colonies collected after two days of growth (**Figure 1B**). Four of these suppressors have either a mutation in the promoter region of *recR*, or a missense mutation either in *recR*, *recO* or *type I restriction endonuclease*, with additional mutations (**Table S1**). We focused on *recRA144P* and *recOS79LS80P* mutants because AlphaFold 3 predicted that the locations of these changed amino acids are near the interface between RecO and RecR (**Figure 2A**). Therefore, these mutations may affect the interaction between the two proteins or their functions individually or as a complex.

**Figure 2.**
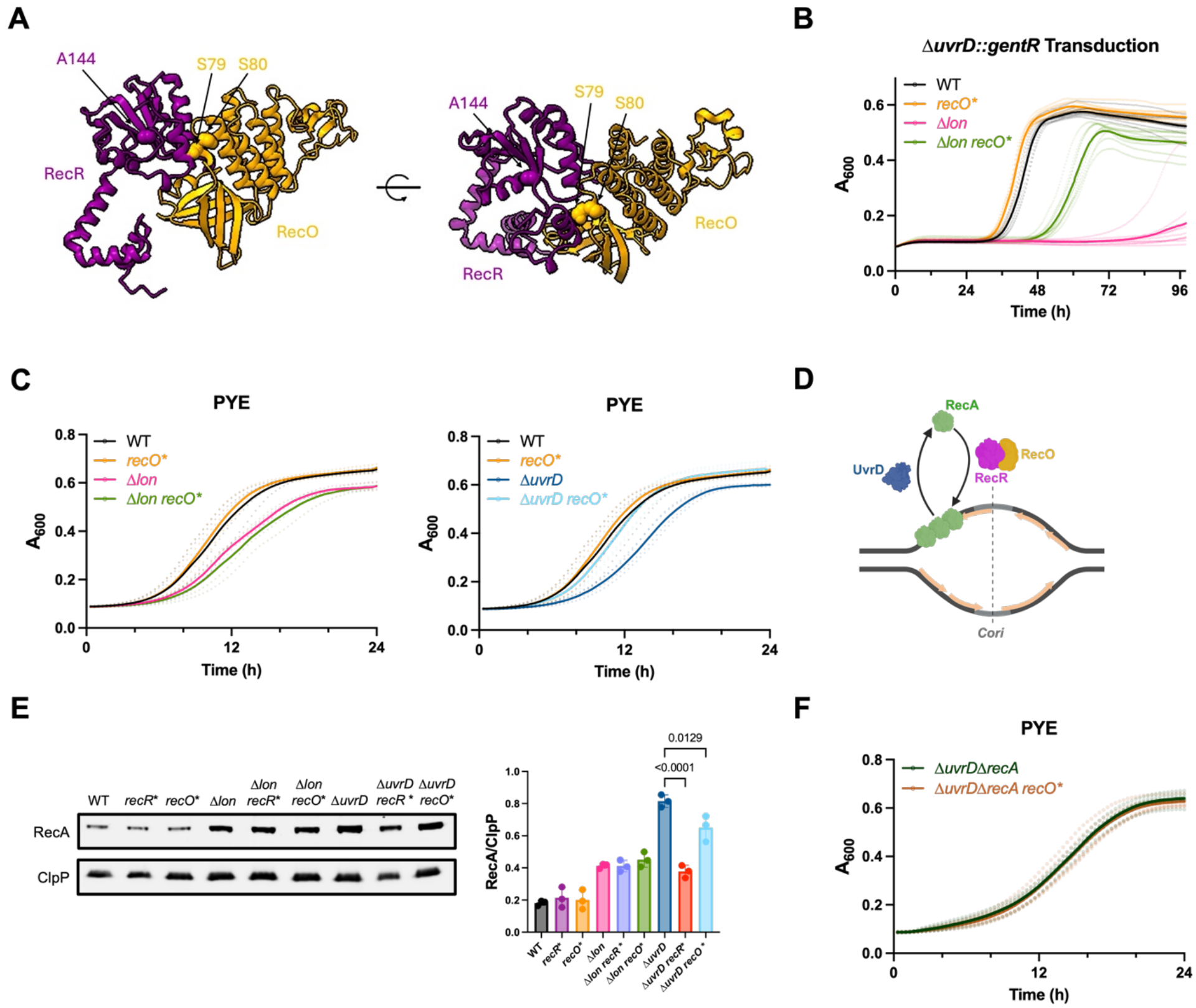
Mutations in *recO* and *recR* suppress the synthetic lethality of Δ*lon*Δ*uvrD* and phenotypes of Δ*uvrD*. **(A)** AlphaFold 3 prediction of the RecOR complex with suppressor mutation sites (spheres) mapped near the RecOR interface (ipTM 0.78). **(B)** Growth curves of WT, *recO*\*, Δ*lon*, and Δ*lon recO*\* transduced with Δ*uvrD::gent^R^* phage. Means of growth curves are shown in solid lines for each strain obtained from four independent experiments (replicate data shown in reduced opacity). **(C)** Growth curves of the WT, *recO*\*, Δ*lon*, Δ*lon recO*\*, Δ*uvrD*, and Δ*uvrD recO*\* cells in PYE medium. Means of growth curves are shown in solid lines for each strain obtained from four independent experiments (replicate data shown in reduced opacity). **(D)** Model for RecA-ssDNA nucleoprotein filament formation catalyzed by RecA-loading activity of RecOR complex and unloading activity of UvrD helicase. (Created in BioRender. Putun, H. https://BioRender.com/aea4xsq) **(E)** Western blot analysis of RecA and ClpP proteins in exponential phase cells. A representative image and quantifications of triplicate experiments are shown with the means and standard deviations. RecA levels were normalized to the loading control ClpP levels. Reported p_adj_-values are from Tukey’s multiple comparisons tests. **(F)** Growth curves of the Δ*uvrD*Δ*recA* and Δ*uvrD*Δ*recA recO*\* strains in PYE. Means of growth curves are shown in solid lines for each strain obtained from three independent experiments (replicate data shown in reduced opacity).

To validate that *recRA144P* (*recR*\*) and *recOS79LS80P* (*recO*\*) are the real suppressors of the synthetic lethality rather than other mutations, we generated these RecO and RecR alleles individually in wild type and Δ*lon* backgrounds and measured viabilities after transducing with Δ*uvrD*. Phage transduction assays revealed that the synthetic lethality between the loss of *lon* and the loss of *uvrD* is rescued by *recO*\* (**Figure 2B**) and recR* mutations both on agar, in terms of colony formation and size, (**Figure S2C**) and in liquid media (**Figure S2D**). Finally, we tested the impact of *recO*\* and *recR*\* individually on the growth of Δ*lon* and Δ*uvrD* strains. We observed that these alleles improve the growth rate of Δ*uvrD* but not that of Δ*lon* under normal growth conditions in PYE (**Figure 2C**, **Figure S2E**).

RecOR is known to be important for loading of RecA onto DNA substrates^22^ and in *E. coli* UvrD evicts RecA from DNA^24,26,27,35^ **(Figure 2D)**. We therefore explored whether the RecO and RecR alleles improve the viability of Δ*lon*Δ*uvrD* by reducing the toxicity of excess RecA bound to DNA in the absence of UvrD. RecA levels are significantly elevated in Δ*lon* compared to wild type, and they are even higher in Δ*uvrD*, especially during exponential growth (**Figure S3A**), suggesting a replication-dependent increase in RecA levels. The RecO* and RecR* alleles suppress this RecA elevation in Δ*uvrD* cells but fail to do so in Δ*lon* cells (**Figure 2E**), indicating that these mutants specifically alleviate the RecOR-dependent, replication-associated RecA burden that arises from UvrD loss rather than the RecA elevation caused by loss of Lon. This selective effect on RecA dynamics likely explains why RecO* and RecR* rescue the growth defect of Δ*uvrD* but not that of Δ*lon*. In agreement with this, generating the *recO*\* in a Δ*uvrD*Δ*recA* background results in no growth improvement (**Figure 2F**), confirming that RecA is the principal target through which *recO*\* suppresses the Δ*uvrD* growth defect.

To examine whether the increased RecA abundance is accompanied by changes in its cellular organization, we ectopically expressed RecA-YFP in exponentially growing cells **(Figure 3A)**. Both Δ*lon* and Δ*uvrD* cells exhibited more RecA-YFP foci than wild type cells even in the absence of an external stressor **(Figure 3B)**. Moreover, these foci have stronger intensity **(Figure 3C)** and are longer **(Figure 3D)** in Δ*lon* and Δ*uvrD* compared to wild type. We observed a broader distribution of both the intensity and the length of filaments especially in Δ*uvrD* within individual biological replicates **(Figure S3B)**. Importantly, *recO*\* suppresses the increases in the abundance, the fluorescence intensity, and the length of RecA-YFP foci in Δ*uvrD* background. Together, our results implicate RecA loading modulation as the specific mechanism by which the RecOR alleles partially suppress the Δ*lon*Δ*uvrD* synthetic lethality.

**Figure 3.**
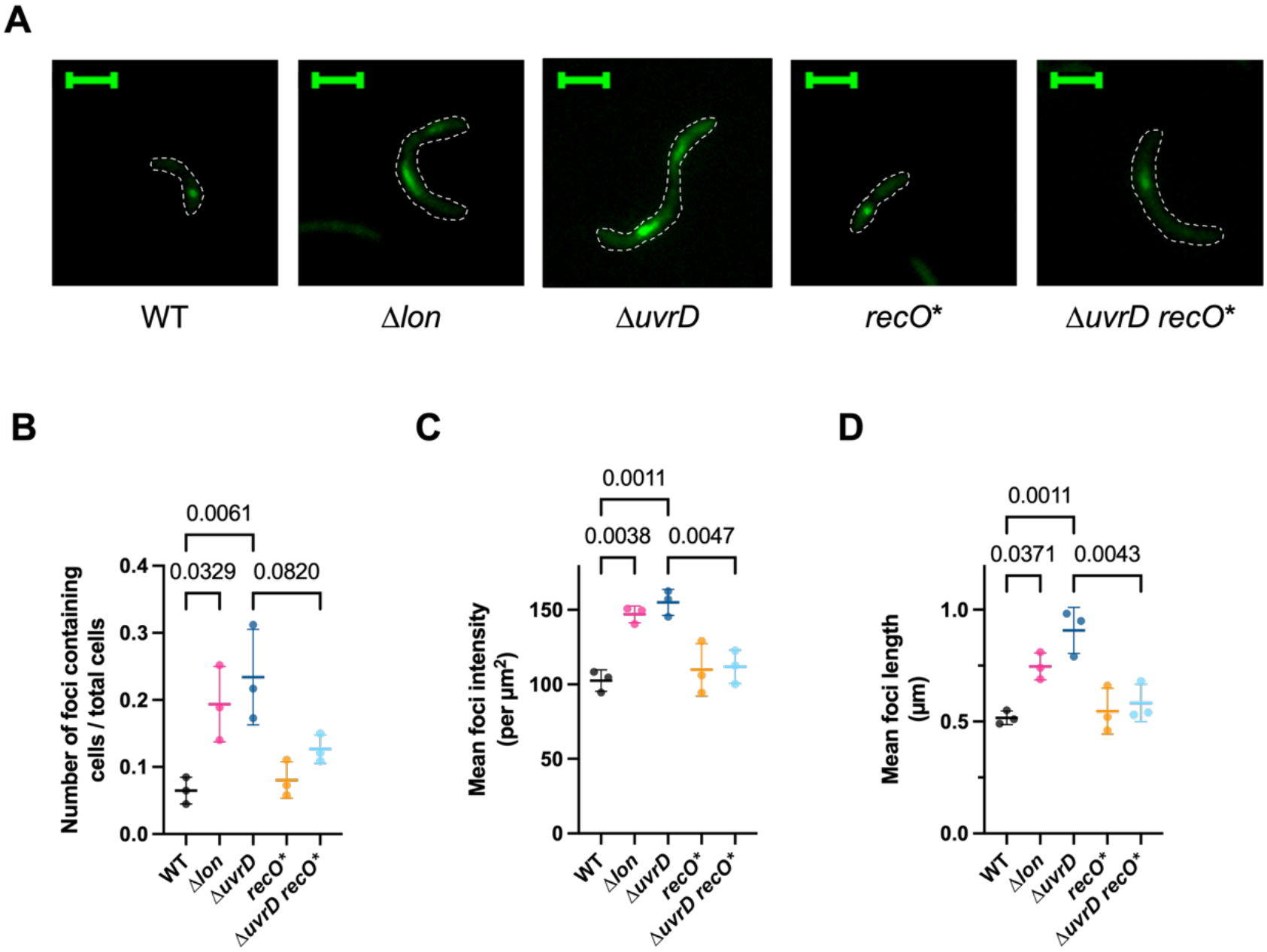
RecA-YFP forms brighter and longer foci in Δ*lon* and Δ*uvrD* cells, and *recO*\* suppresses this effect in Δ*uvrD*. **(A)** Representative images of WT, Δ*lon*, Δ*uvrD*, *recO*\*, and Δ*uvrD recO*\* cells expressing *recA-YFP* ectopically at low levels from a xylose-inducible promoter on the chromosome in a wild type *recA* background. (Scale bars, 2 µm) Cells were induced with 0.03% xylose for 90 minutes before imaging and otherwise kept in 0.2% glucose. **(B)** For the strains listed in (A), the number of RecA-YFP foci containing cells were quantified and normalized to the total number of cells (n>1200) across three biological replicates. **(C)** Mean intensity and **(D)** mean length of foci with standard deviation were quantified across multiple cells (50 cells per strain per replicate) from each biological replicate. Lines represent the means and error bars represent the standard deviation. Reported p_adj_-values in (B-D) are from Tukey’s multiple comparisons tests.

### Replication overinitiation drives the synthetic lethality of Δ*lon*Δ*uvrD*

To further identify the Lon-dependent driver of the synthetic lethality, we took advantage of existing suppressor strains. The Δ*lon clpXG178A* (Δ*lon clpX*\*) suppressor, previously characterized by our group, improves growth by restoring the degradation of several Lon substrates^36^. Interestingly, we found that *uvrD* was readily deleted in this background (**Figure 4A**). Because the replication initiator DnaA is a known substrate of Lon that is rescued by the ClpX* mutation in the suppressor background, we focused on its role.

**Figure 4.**
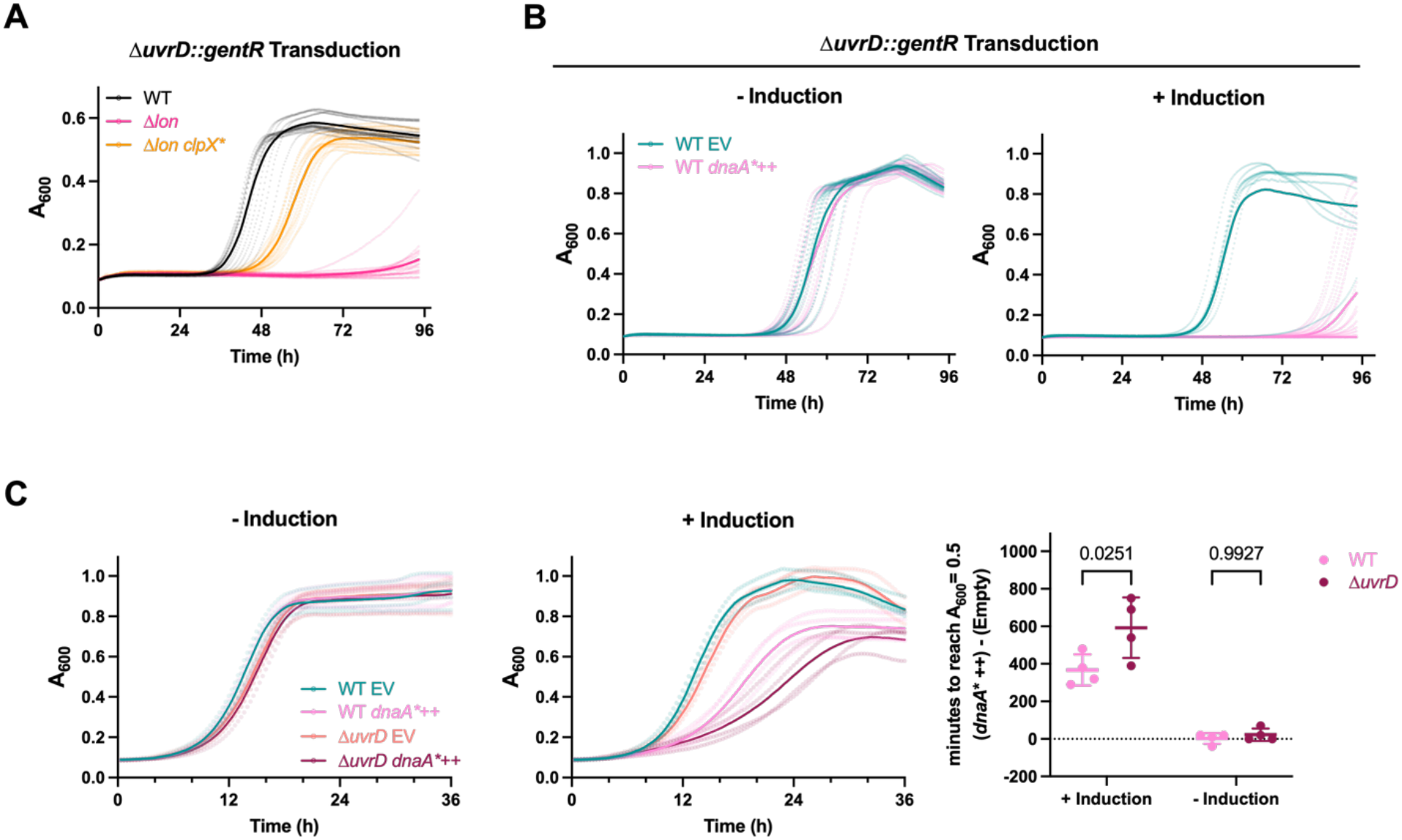
Replication overinitiation drives the synthetic lethality of Δ*lon*Δ*uvrD*. **(A)** Growth curves of WT, Δ*lon*, and Δ*lon clpX*\* (Δ*lon clpXG178A*) strains after transduction with Δ*uvrD::gent^R^* φCr30 phage. Means of growth curves are shown in solid lines for each strain obtained from three independent experiments (replicate data shown in reduced opacity). **(B)** Growth curves of WT cells expressing either the empty pRXMCS-5::*tet^R^* vector (EV) or the pRXMCS-5::*dnaAR357A*::*tet^R^* overexpression vector (*dnaA*\*++) after transduction with Δ*uvrD::gent^R^* φCr30 phage. Xylose (+Induction) was added to the medium for inducible expression of DnaA*. The cells were kept in glucose (-Induction) to repress the expression of DnaA*. Means of growth curves are shown in solid lines for each strain obtained from four independent experiments (replicate data shown in reduced opacity). **(C)** Growth curves of the WT and Δ*uvrD::gent^R^* cells expressing either the empty pRXMCS-5::*tet^R^* vector or the DnaA* overexpression vector. Means of growth curves are shown in solid lines for each strain obtained from four independent experiments (replicate data shown in reduced opacity). The growth delay in DnaA* overexpressing cells relative to the empty vector expressing cells at A_600_ of 0.5 was quantified. Lines represent the means and error bars represent the standard deviation. Reported p_adj_-values are from Tukey’s multiple comparisons tests.

The over-replication phenotype of Δ*lon* has already been shown by our group and others using a flow cytometry approach^36^. Building on this, we predicted that the surplus of DnaA activity in Δ*lon* would cause over-initiation of replication that could have toxic consequences in the absence of UvrD helicase due to replication fork collisions and collapse. To test this hypothesis, we expressed a constitutively active allele of DnaA, DnaAR357A^37^ (DnaA*), from a low copy plasmid in an otherwise wild type background. While cells harboring an empty plasmid could be transduced with Δ*uvrD*, cells inducing DnaA* were unable to be efficiently transduced (**Figure 4B**). This was not due to fitness defects from the transducing process or overexpression of DnaA alone as non-*uvrD* markers did not show the same dramatic defect (**Figure S4A**). Consistent with this transduction evidence, expression of DnaA*\** causes a larger decrease in growth rate of Δ*uvrD* strains compared to wild type cells (**Figure 4C**). This supports our model that Δ*uvrD* cannot tolerate excess DnaA activity in Δ*lon* background. We also found that DnaA*\** overexpression results in increased RecA levels (**Figure S4B**), linking the excess DnaA activity in Lon-deficient cells with the RecA elevation seen in that strain.

Besides RecA, other DNA-binding proteins can potentially form persistent complexes on DNA that would require helicase activity of UvrD. To explore whether excess DnaA has an impact on growth in the absence of RecA, we repeated the growth curves with Δ*recA* and Δ*uvrD*Δ*recA* strains. If the lethality of DnaA* overexpression was exclusively RecA-dependent, we would not expect to see a difference in the growth delay for both strains. Our results do not support this RecA-exclusive hypothesis as we observed that Δ*uvrD*Δ*recA* is worse at tolerating excess DnaA* than Δ*recA* (**Figure S4C**). This suggests that in addition to RecA clearance, UvrD likely evicts other factors under replication overinitiation stress that are necessary to overcome the toxicity of excess DnaA.

### Repression of replication initiation by stabilizing CtrA suppresses the synthetic lethality of Δ*lon*Δ*uvrD*

CtrA and DnaA compete for *Caulobacter crescentus* origin of replication (*Cori*) binding^38,39^. Their regulated proteolysis by ClpXP and Lon, respectively, is a key factor regulating replication initiation (**Figure 5A**). PopA is the adaptor protein of ClpXP, an AAA+ family protease, and is required for the degradation of CtrA, a repressor of DNA replication^40^. Our Tn-seq analysis revealed higher number of transposon insertions in *popA* for Δ*lon* strains compared to wild type (**Figure S5A**), suggesting that *popA* is more dispensable in Δ*lon*. We reasoned that this may be due to accumulation of stabilized CtrA that then represses the overinitiation due to excess DnaA activity in *Δlon*. We therefore tested if PopA-mediated changes in CtrA levels could be another way to manipulate replication initiation in an effort to understand the synthetic lethality.

**Figure 5.**
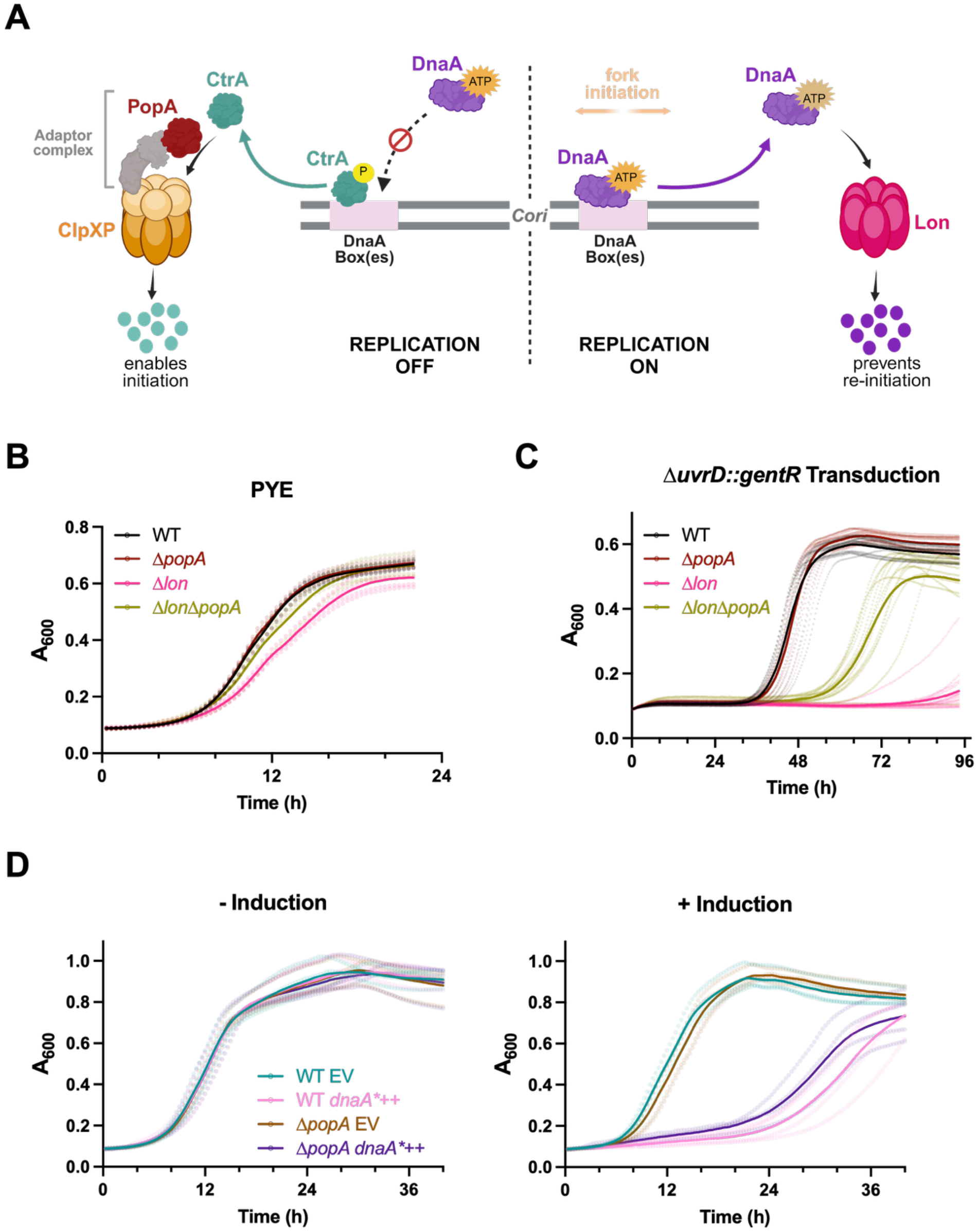
Stabilization of CtrA suppresses the toxicity of replication overinitiation. **(A)** Model for cell cycle regulated competition between CtrA and DnaA at the *Caulobacter crescentus* origin of replication (*Cori*). Phosphorylated CtrA bound at *Cori* occludes the DnaA boxes and blocks initiation (replication OFF). ClpXP-PopA-mediated proteolysis of CtrA licenses DnaA-ATP binding at *Cori* and replication firing (ON). Subsequent conversion of DnaA-ATP to DnaA-ADP and its degradation by Lon protease prevent re-initiation within the same cell cycle. (Created in BioRender. Putun, H. https://BioRender.com/5cnr44p) **(B)** Growth curves of WT, Δ*popA*, Δ*lon*, and Δ*lon*Δ*popA* cells in PYE. Means of growth curves are shown in solid lines for each strain obtained from four independent experiments (replicate data shown in reduced opacity). **(C)** Growth curves of the WT, Δ*popA*, Δ*lon*, and Δ*lon*Δ*popA* strains after transduction with Δ*uvrD::gent^R^* phage. Means of growth curves are shown in solid lines for each strain obtained from three independent experiments (replicate data shown in reduced opacity). **(D)** Growth curves of the WT and Δ*popA::tet^R^* cells expressing either the empty pBXMCS-6::*chlorR* vector (EV) or pBXMCS-6::*dnaAR357A*::*chlor^R^* vector (*dnaA*\*++). Xylose (+Induction) was added to the medium for inducible expression of DnaA*. The cells were kept in glucose (-Induction) to repress the expression of DnaA*. Means of growth curves are shown in solid lines for each strain obtained from four independent experiments (replicate data shown in reduced opacity).

Consistent with the Tn-seq, we observed that deletion of *popA* suppresses the growth defect of Δ*lon* in PYE (**Figure 5B**) and results in elevated CtrA levels, consistent with loss of CtrA degradation (**Figure S5B**). The deletion of *popA* partially rescued the synthetic fitness defect of Δ*lon* with Δ*uvrD* (**Figure 5C**), strengthening our model that replication overinitiation is the source of the synthetic lethality. Δ*popA* was also more tolerant of excess DnaA* than wild type cells, supporting our hypothesis that stabilized CtrA suppresses the toxicity of DnaA-induced replication overinitiation (**Figure 5D**).

Together our work supports a critical need to balance replication initiation with repair helicases’ levels. Perturbing this due to excess DnaA activity, either by stabilization or by overexpression, results in cells that are sensitized to loss of UvrD. Rebalancing this either by decreasing the loading of RecA or by reducing initiation through stabilization of the CtrA replication inhibitor restores growth and viability (**Figure 6**).

**Figure 6.**
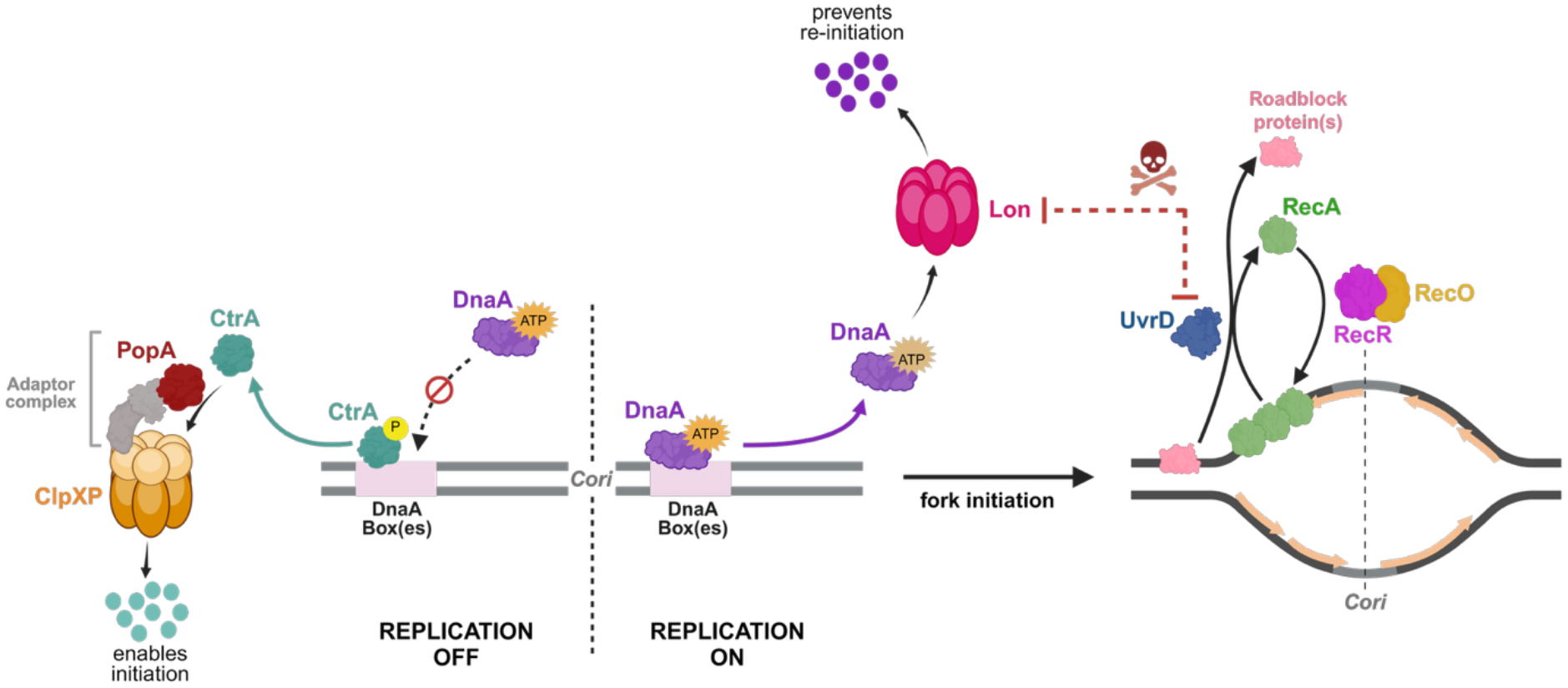
Model for the regulation of replication integrity by the activities of Lon, UvrD, and other regulatory proteins. We propose that the stabilization of DnaA in the absence of Lon causes overinitiation of replication. With the firing of more replication forks and the decrease in the fork velocity^34^, there are more occurrences of fork collapse in Δ*lon* that requires the fork-clearing role of UvrD. In the absence of both proteins, cells cannot tolerate the replication stress resulting in the synthetic lethality phenotype. Excess CtrA due to loss of PopA inhibits origin firing by occupying DnaA boxes at the *Caulobacter crescentus* origin of replication (Cori) and suppresses this dependence. (Created in BioRender. Putun, H. https://BioRender.com/q3iqy2z)

## DISCUSSION

In this study, we elucidated the genetic and mechanistic basis of the synthetic lethality between Lon protease and UvrD helicase in *Caulobacter crescentus*. Our findings support a model in which Lon-dependent proteolysis of DnaA prevents overinitiation of replication, and UvrD is required to clear the fork-associated arising principally from persistence of loaded RecA when this control is lost. This model establishes a functional link between Lon’s role in replication initiation control and UvrD’s role in DNA maintenance and explains why their combined loss is lethal in *Caulobacter*.

A connection between Lon protease and the DNA damage response is well established in gammaproteobacteria, where Lon degrades specific SOS-regulated substrates such as the FtsZ assembly inhibitor SulA, to modulate damage recovery ^31,32,41–44^. Notably, the key Lon substrate that mediate this DNA damage link in gammaproteobacteria is absent in *Caulobacter crescentus* although *Caulobacter* cells lacking Lon are sensitive to genotoxic chemicals and cannot tolerate loss of UvrD, a crucial DNA damage response factor. Our findings that Δ*lon* cells are not differentially sensitive to UV or ionization radiation argue against a universal role for Lon in mitigating DNA damage in general. This left us to understand the root cause of the synthetic lethality between *uvrD* and *lon* that we originally interpreted as evidence of a general role of Lon in DNA damage.

A synthetic lethality between loss of *lon* and *uvrD* is not unique to *Caulobacter*. In *Escherichia coli*, Δ*lon* is incompatible with Δ*uvrD* and many other SOS-inducing mutations, such as *dam*, *priA*, and *polA*^45^. However, in *Caulobacter crescentus*, Δ*lon* tolerates many SOS-inducing mutations, including Δ*recA* and Δ*imuB*, but not Δ*uvrD*^33^. We reasoned that this Δ*uvrD*-specific lethality in a Δ*lon* background reflects a specific functional relationship between Lon and UvrD, illustrating the differences in mechanisms of lethality between the two organisms. Given this phenotype in the absence of external DNA damaging stress, this synthetic lethality phenotype suggests that UvrD performs an essential genome-maintenance function in *Caulobacter* as well.

Our suppressor screen identified mutations in the RecA-loading complex RecOR as suppressors of the Δ*lon*Δ*uvrD* synthetic lethality. This finding implicates excessive RecA nucleoprotein filament formation as a contributing factor to this lethal phenotype, consistent with the deleterious persistent RecA filaments loaded by RecFOR at blocked forks in *E. coli*, which UvrD counteracts^25,46^. We show that even in the absence of additional genotoxic insults, loss of *uvrD* or *lon* results in reduced growth and elevated RecA foci in *Caulobacter*. Interestingly, the *recO*\* and *recR*\* alleles that suppress the synthetic lethality improve the growth of Δ*uvrD* but not that of Δ*lon*. Visualization of ectopic RecA-YFP shows that the RecA filaments are longer and brighter in Δ*lon* and Δ*uvrD* compared to wild type, an effect suppressed by the *recO*\* allele in Δ*uvrD*. Together, these results indicate that a core consequence of loss of *uvrD* is RecOR-loaded persistent RecA filaments that are lethal in the absence of Lon, suggesting a source of replication stress that we next sought to uncover.

Using the Δ*lon clpX\** suppressor, which restores DnaA degradation in the absence of Lon^36^, we identified stabilization of DnaA in the Δ*lon* background as the primary source of the synthetic lethality. In the absence of Lon, accumulation of ATP-bound DnaA beyond its normal physiological levels results in overinitiation of replication that generates replication stress when the resulting forks are not cleared and collide with each other. Overexpressing the stable and hyperactive DnaA* allele in otherwise wild type cells recapitulated synthetic lethality with Δ*uvrD*, increased RecA levels, and decreased viability in rich PYE media. Further supporting this model, reducing replication initiation by stabilization of the CtrA inhibitor is sufficient to rescue the Δ*lon*Δ*uvrD* lethality. Finally, we note that RecA is likely not the only persistent protein that restricts Δ*uvrD* growth as cells lacking *uvrD* and *recA* are still sensitive to excess replication initiation.

These results are synthesized in the model presented in Figure 6. In *Caulobacter* wild type cells, Lon degrades DnaA to restrict replication initiation to once per cell cycle. In the Δ*lon* mutant, DnaA is stabilized, leading to overinitiation. The firing of additional replication forks within a single cell cycle leads to more frequent fork stalling and collapse and a critical need for RecA loading/unloading cycles. Under normal conditions, UvrD resolves these fork-associated problems through its fork-reversal and protein-displacement activities as characterized in gammaproteobacteria. In the Δ*lon*Δ*uvrD* double mutant, the increased burden of collapsed forks cannot be resolved, and cells succumb to lethal replication stress. These dependencies can be manipulated by slowing replication initiation and reducing the loading of RecA, demonstrating the “just right” balance of these processes required for normal growth.

### Limitations of the study

Limitation of this work include the focus on a single species of bacteria and the possibility of other Lon substrates factoring into the model. We have only examined this phenotype in *Caulobacter crescentus*, where Lon’s contribution to DNA maintenance is centered on replication control rather than on the SOS-specific substrate degradation that characterizes the gammaproteobacterial model. Whether the functional relationship between Lon-mediated replication control and UvrD-mediated fork clearance extends to other alphaproteobacteria, many of which share *Caulobacter*’s reliance on Lon for DnaA degradation and its lack of SulA, is an open question with implications for understanding the evolution of Lon’s DNA maintenance function across bacterial lineages. In addition, while we show that DnaA stabilization is the primary driver of this synthetic lethality, it may not be the only Lon substrate relevant to the phenotype. Stabilization of other Lon substrates could also affect DNA integrity.

## MATERIALS AND METHODS

### Growth media and conditions

All *Caulobacter crescentus* strains were grown in peptone-yeast extract (PYE) medium (2 g/L peptone, 1 g/L yeast extract, 1 mM MgSO_4_, and 0.5 mM CaCl_2_) with aeration at 30°C unless otherwise noted. For growth on solid media, PYE media containing 1.5% agar (w/v) was used. Gene expression from xylose promoter was induced by adding 0.2% (w/v) xylose, unless otherwise noted, after overnight growth in 0.2% (w/v) glucose. The following antibiotic concentrations were used for selection (solid-liquid): gentamicin (5-0.5 µg/mL), spectinomycin (100-25 µg/ml), kanamycin (25-5 µg/mL), chloramphenicol (1-1 µg/ml), and tetracycline (2-1 µg/mL).

### Plasmid construction

Plasmids used in this study are listed in Table S2. To generate *Caulobacter crescentus* strains expressing the RecO* or RecR* mutant (as the sole copy), we amplified ∼2.8 and ∼2.5 kb DNA fragments, respectively, including 1 kb upstream (5’ UTR) and 1 kb downstream (3’ UTR) regions of the *recO* and *recR* together with the coding sequence with the point mutations. Single colonies from the original Δ*lon*Δ*uvrD* suppressors carrying the *recO\** and *recR\** mutations were used as template for the amplifications. pNTPS138 vector, containing kanamycin resistance and *sacB* marker for sucrose sensitivity, was digested with HindIII and EcoRI restriction enzymes and purified through spin column method. The amplified fragments and the digested suicide vector were assembled by using Gibson assembly and subsequently transformed into chemically competent TOP10 *E. coli* cells. Transformants were selected on LB agar plates supplemented with kanamycin. The resulting plasmids (pNTPS138-*recO\** and pNTPS138-*recR\**) were isolated, purified and the *recO\** and *recR\** fragment insertions were confirmed by PCR amplifications.

To generate *recO* and *recR* deletion strains, the same pNTPS138 vector was used. The 5’ UTR and 3’ UTR of each gene along with chloramphenicol resistance cassette were PCR amplified and inserted into HindIII-EcoRI digested pNTPS138 using Gibson assembly. The reactions were then transformed into chemically competent TOP10 *E. coli*cells and selected on chloramphenicol containing LB agar plates. The complete constructs (pNTPS138-Δ*recO::chlor^R^* and pNTPS138-Δ*recR::chlor^R^*) were isolated from chloramphenicol resistant colonies, purified and the insertions were confirmed by PCR amplifications.

### Strain construction

Strains used in this study are listed in Table S3. All the mutant *Caulobacter crescentus* strains used in this study were generated from the original NA1000 (wild type) strain. Δ*recO::chlor^R^,* Δ*recR::chlor^R^, Δlon* Δ*recO::chlor^R^*, and Δ*lon* Δ*recR::chlor^R^* strains were generated by transforming electrocompetent wild type and Δ*lon Caulobacter* cells with the respective pNTPS138 constructs. Transformants were primarily selected on PYE agar plates containing kanamycin. Kanamycin resistant colonies were grown overnight in PYE and streaked onto PYE agar supplemented with 3% (w/v) sucrose and chloramphenicol (0.5 µg/ml). 40 resistant colonies were picked, resuspended in 100 µl PYE in a 96-well plate, and spot plated onto PYE agar plates containing either kanamycin or chloramphenicol. The colonies from spots that grew only on chloramphenicol but not on kanamycin were considered to have recombined successfully and excised the pNTPS138 backbone and were harvested after growing overnight in chloramphenicol containing PYE.

*recO\**, Δ*lon recO\**, *recR\**, and Δ*lon recR\** strains were generated by transforming electrocompetent Δ*recO::chlor^R^,* Δ*recR::chlor^R^, Δlon* Δ*recO::chlor^R^*, and Δ*lon* Δ*recR::chlor^R^* strains with the respective pNTPS138 constructs. Primary selection was done by plating transformants on PYE agar supplemented with kanamycin. Single colonies were grown overnight in PYE and streaked onto PYE agar supplemented with 3% (w/v) sucrose for secondary selection. 40 sucrose-resistant colonies were picked, resuspended in 100 µl PYE in a 96-well plate, and spot plated onto PYE agar or PYE agar either with kanamycin or chloramphenicol. Chloramphenicol sensitive colonies were considered to undergone allelic exchange (swapping deletion with the point mutation) and kanamycin sensitive colonies were considered to have excised the pNTPS138 backbone. Therefore, colonies that grew on PYE but not on chloramphenicol and kanamycin were grown overnight in PYE and harvested. Δ*uvrD recO\** and Δ*uvrD recR\** strains were generated by φCr30 phage transduction of Δ*uvrD::gent^R^* into *recO\** and *recR\** backgrounds. Δ*uvrD*Δ*recA recO\** strain was generated by φCr30 phage transduction of Δ*recA::chlor^R^* into Δ*uvrD recO\** background. All the colonies obtained via phage transduction were streaked three consecutive times onto antibiotic-containing PYE agar plates to eliminate phage contamination.

Δ*lon* P*_xyl_-recA-YFP* and Δ*uvrD* P*_xyl_-recA-YFP* strains were generated by transducing wild type P*_xyl_-recA-YFP::spec^R^* with Δ*lon::gent^R^* and Δ*uvrD::gent^R^* phages, respectively. *recO*\* P*_xyl_-recA-YFP* and Δ*uvrD recO*\* P*_xyl_-recA-YFP* strains were generated by transducing Δ*uvrD::gent^R^* and *recO*\* with P*_xyl_-recA-YFP::spec^R^* phage.

For xylose-inducible expression of mutant *dnaA (dnaA*)*, the pRXMCS-5::*tet^R^*::*dnaAR357A* plasmid was transformed into electrocompetent wild type, Δ*uvrD::gent^R^*, Δ*recA::chlor^R^*, and Δ*uvrDΔrecA* cells and the selection was performed on PYE agar supplemented with tetracycline. Colonies were streaked onto tetracycline containing PYE agar plates for secondary selection. The same strains were also transformed with the empty pRXMCS-5::*tet^R^* vector as control. Δ*uvrDΔrecA* strain was previously generated by transducing Δ*recA::chlor^R^* into Δ*uvrD::gent^R^* using the φCr30 phage. For inducible expression of *dnaA\** in wild type and Δ*popA::tet^R^* backgrounds, the pBXMCS-6::*chlor^R^*::*dnaAR357A* plasmid was electroporated into the strains with the empty pBXMCS-6::*chlor^R^* electroporation in parallel. Δ*lonΔpopA* strain was generated by using the Δ*popA::tet^R^* φCr30 phage.

### Whole genome sequencing

Genomic DNAs from overnight grown or exponentially growing cultures were isolated using Monarch^®^ Spin gDNA Extraction Kit (New England Biolabs). Nanodrop 2000c spectrophotometer (Thermo Fisher) was utilized to measure the concentration and purity of extracted DNAs. Samples were sent to Plasmidsaurus for whole genome sequencing, which is performed using the Oxford Nanopore Technology. For the analysis of the samples, *breseq*^47^ was used to predict the gene mutations.

### Phage lysate preparation

Phage lysates from the donor strains were prepared by mixing 500 µl of the exponentially growing donor strain with 5 µl of φCr30 phage at three different dilutions (1, 1:10, 1:100). The cell:phage mixture was incubated at room temperature for 15 minutes. The mixture was then added to 4 ml of molten soft PYE agar (0.3%) and poured onto a solidified PYE agar (1.5%) plate. After overnight incubation at 30°C, soft agar from the dilution plate with plaques was scraped off and resuspended in 5 ml of PYE per the number of dilution plate being used. 100 µl of chloroform was added to the suspension which was then rigorously vortexed for 2 minutes. The suspension was shaken for 1 hour on a rocking shaker and centrifuged at 8000rpm for 30 minutes to get rid of remaining donor cells. The supernatant (phage lysate) was transferred to a new conical, 100 µl of chloroform was added. The lysate was vortexed and stored at 4°C for further use.

### Phage transduction experiments

Overnight cultures were normalized to an OD_600_ of 1.0 in PYE medium in 200 µl. 50 µl of irradiated (autocrosslinked at 1200 J/m^2^) phage lysate was added to the cells. After an incubation for 1 hour at room temperature, the samples were centrifuged at 7000xg for 2 minutes and resuspended in 50 µl (agar plates) or 500 µl (liquid growth curves) PYE. To grow on solid media, the cells were spread on PYE agar plates supplemented with antibiotic. The plates were incubated at 30°C for 2-3 days and the images were taken by using a Syngene G:Box. For the Δ*uvrD::gent^R^* transductions, the colonies grew after two- and three-days of growth were streaked onto PYE agar to compare their viabilities. For liquid growth curves, the cells were recovered at 30°C shaking incubator (190 rpm) for 1 hour before diluting 1:50 in gentamicin containing PYE. 200 µl of the 1:50 diluted cells were transferred into multiple wells of the 96-well plate. The plates were incubated at 30°C in BioTek Epoch 2 microplate reader with continuous shaking at 567 cpm, and measurements at OD_600_ were recorded every 20 minutes for 96 hours. All experiments were performed in at least three biological replicates (with ≥1 technical replicate). Both biological and technical replicates are shown on the graphs.

For DnaA* overexpression experiments, strains carrying either the empty vector (EV; pRXMCS-5) or the xylose inducible *dnaAR357A* expression plasmid (*dnaA*\*++; pRXMCS-5-*dnaAR357A*) were grown overnight in PYE medium supplemented either with 0.2% glucose (-Induction) or 0.2% xylose (+ Induction) and tetracycline. OD_600_ of overnight cultures were measured and normalized to 1.0 in PYE medium containing tetracycline and the same sugar source that they were grown overnight with. The same protocol described above was followed, except the samples were kept in tetracycline and appropriate sugar source for induction. Gentamicin was added to the growth medium at the dilution step as described.

### DNA damage sensitivity spot titration assays

For UV stress experiments, overnight cultures were initially diluted to an OD_600_ of 1.0 in PYE medium. Subsequently, seven 10-fold serial dilutions were prepared in PYE medium in a 96-well plate. 3 µl aliquots from serial dilutions were spotted on PYE-agar using a multi-channel pipette. Cells were irradiated at indicated UV-C (254 nm) dose by placing the agar plates (lid-off) in the middle of the Stratalinker UV Crosslinker. The UV lamp was warmed up prior to irradiating the cells by doing a two minutes prerun. The plates were then covered with their lids and incubated at 30°C for 2-3 days.

For gamma radiation, overnight cultures were normalized to the OD_600_ of 1.0 in 1 ml PYE. 300 µl of cells were transferred to 0.6 ml tubes. The tubes were placed in a 50 ml conical, while the rest of the cells were kept at room temperature as control. The conical was placed inside the gamma irradiator which uses cesium-137 as the ionizing source. The samples were exposed to 200 Grays of radiation for ∼150 minutes (∼1.4 Grays per minute) at room temperature. After the irradiation was complete, the OD_600_ of control and irradiated cells were measured. 10-fold serial dilutions were prepared in PYE medium in a 96-well plate and 3 µl aliquots from serial dilutions were spotted on PYE-agar. The plates were incubated at 30°C for 2-3 days.

For mitomycin C stress, overnight cultures were normalized to the OD_600_ of 1.0 in PYE medium and serial dilutions were performed as described. 3 µl aliquots from serial dilutions were spotted on PYE-agar or PYE-agar supplemented with 0.4 µg/ml mitomycin C (Sigma, #M0503). The plates were incubated at 30°C for 2-3 days. The images were taken by using a Syngene G:Box. All experiments were performed in at least three biological replicates. Δ*recA* strain was used as a control due to its known DNA damage sensitivity. UV and mitomycin C experiments were performed with cells at both exponential and stationary growth phase and same phenotypes were observed independently of the cells’ growth phase.

### Bacterial growth curves

Overnight cultures were initially diluted to an OD_600_ of 0.8 in PYE medium. Subsequently, 2 10-fold serial dilutions were prepared in PYE medium in a 96-well plate to have starting OD_600_ of 0.008. The plates were incubated at 30°C in BioTek Epoch 2 microplate reader with continuous shaking at 567 cpm, and absorbance measurements at 600 nm (A_600_) were recorded every 20 minutes for 24 hours. Bacterial growth was quantified by absorbance at 600 nm in two formats: a conventional spectrophotometer with 1 cm path length (cuvette measurements, reported as OD_600_) and a plate reader (200 µL per well, clear flat-bottom 96-well plate, reported as A_600_). Because the effective optical path length in microplate wells is shorter than 1 cm, A_600_ values are systematically lower than OD_600_ values and the two are not directly comparable. We therefore determined an instrument-specific conversion factor; A_600_ readings were 0.44-fold of the corresponding OD_600_ values. All growth curves in the figures report raw A_600_ values without conversion; the conversion factor is provided to allow comparison with conventional spectrophotometer measurements.

For DnaA* overexpression experiments, strains carrying either the empty vector (EV; pRXMCS-5 or pBXMCS-6) or the xylose inducible *dnaAR357A* expression plasmid (*dnaA*\*++; pRXMCS-5-*dnaR357A* or pBXMCS-6-*dnaAR357A*) were grown overnight in PYE medium supplemented with 0.2% glucose and appropriate antibiotic, tetracycline or chloramphenicol. OD_600_ of overnight cultures were measured and normalized to 0.8. 10-fold serial dilutions were prepared twice to have a starting OD_600_ of 0.008 in a 96-well plate. The normalization and dilutions were made in PYE supplemented with antibiotic and with the addition of glucose (-Induction) or xylose (+ Induction) in parallel for each strain at a final concentration of 0.2% (w/v). The 96-well plates were incubated at 30°C in BioTek Epoch 2 microplate reader as explained above. All experiments were performed in at least three biological replicates.

### Western blotting

The cells were harvested at mid-log phase (∼0.5 OD_600_), unless otherwise noted, after normalizing them to OD_600_ of 0.5 in 1ml PYE and centrifuging at 6000xg for 3 minutes. Pellets were resuspended in 50 µl 2X SDS loading dye, boiled for 15 minutes and centrifuged at 21000xg for 15 minutes. 10 µl of samples were loaded into a 10% Bis-TRIS SDS-polyacrylamide gel and electrophoresed for ∼1 hour at 150 V. Proteins were transferred to a nitrocellulose membrane (Cytiva Amersham Protran 0.2 µm) with a semi-dry transfer unit (Hoefer) at 20V for 1 hour. The membranes were blocked with 5% milk (w/v) in 1X TBS-T at room temperature for 1 hour and washed with 1X TBS-T for three times. Primary antibodies were prepared in 5% milk in 1X TBS-T at a 1:5000 dilution for anti-RecA (Abcam, #ab63797), anti-DnaA, anti-Lon, and anti-CtrA, and at a 1:10000 dilution for anti-ClpP. The membranes were incubated with the primary antibodies overnight at 4°C, except anti-ClpP incubation which was carried out at room temperature for an hour. After washing three times with 1X TBS-T, the membranes were incubated with 1:10000 IRDye 800CW goat-anti-rabbit IgG secondary antibody (LI-COR, #926-32211) in 5% milk in 1X TBS-T for an hour at room temperature. After three 1X TBS-T washes, the membranes were scanned using the LI-COR Odyssey CLx imager. Image analysis and quantification were carried out using ImageJ. Protein amounts were normalized by using ClpP as the loading control for each sample. All experiments were performed in biological replicates. Adjusted p-values reported in the figures are from Tukey’s multiple comparisons tests.

### RecA-YFP fluorescence microscopy

P*_xyl_-recA-YFP*, Δ*lon* P*_xyl_-recA-YFP*, Δ*uvrD* P*_xyl_-recA-YFP*, *recO*\* P*_xyl_-recA-YFP*, Δ*uvrD recO*\* P*_xyl_-recA-YFP* and strains were grown on spectinomycin containing PYE agar plates. The cells were grown overnight in PYE supplemented with 0.2% glucose to repress the expression of RecA-YFP. Overnight cultures were diluted to OD_600_ of 0.05 in 0.2% glucose containing PYE and incubated at 30°C shaking incubator for 4 hours. The cells were centrifuged at 6000xg for 10 minutes and resuspended in PYE. The OD_600_ values were measured, and the samples were normalized to the same OD_600_ (to the lowest OD_600_ measured). Equal amounts of cells were aliquoted into two flasks which were supplemented either with 0.03% xylose, to induce RecA-YFP, or 0.2% glucose. After growing at 30°C shaking incubator for 90 minutes, exponentially growing cells (∼0.4 OD_600_) were spotted onto 1% agarose pads supplemented with xylose or glucose, maintaining the same induction condition. The experiment was performed in at least three biological replicates.

Imaging was done by using a widefield fluorescence microscope (Eclipse Ti2, Nikon) with a 60x oil immersion objective. Images were acquired by using NIS-elements software with 600 ms exposure time used for excitation from 465 to 495 nm and emission from 515 to 555 nm. Image analysis was performed using ImageJ. The fluorescent spots (foci) were detected for all samples by setting the same threshold for all. The number of foci containing cells was counted relative to the total number of cells from multiple images within each biological replicate. The fluorescence intensity (per µm^2^) and length (in µm) of 50 randomly selected foci per strain were quantified by drawing a line around and across the foci. The mean values from three biological replicates were plotted and a representative plot of fluorescence intensity and length from a single replicate was included as a supplement to show the distribution of foci properties.

### Transposon sequencing

Previously generated WT and Δ*lon* transposon mutagenesis libraries were utilized^48^. An aliquot of frozen library was thawed in 3.5 ml PYE per replicate per strain and grown overnight at 30°C shaking incubator. Libraries were diluted to OD_600_ of 0.008 in 1 ml PYE and were grown overnight until they reached saturation. The cells were centrifuged and the pellets were flash frozen. Genomic DNAs were extracted from thawed pellets and normalized to the concentration of 50 µg/ml. PCR library preparation, sequencing, and data analysis were performed as described previously^49^.

## ACKNOWLEDGEMENTS

This work was supported by the National Institutes of Health (NIH) grant R35GM130320 awarded to P.C. We thank the Badrinarayanan lab for sharing the P*_xyl_*-*recA*-*YFP* strain used in this study.

## AUTHOR CONTRIBUTIONS

Conceptualization: H.P. and P.C.; investigation: H.P.; writing: H.P. and P.C.; funding acquisition: P.C.; supervision: P.C.

## DECLARATION OF INTEREST

The authors declare no competing interests.

---

**Supplementary Figure 1.**
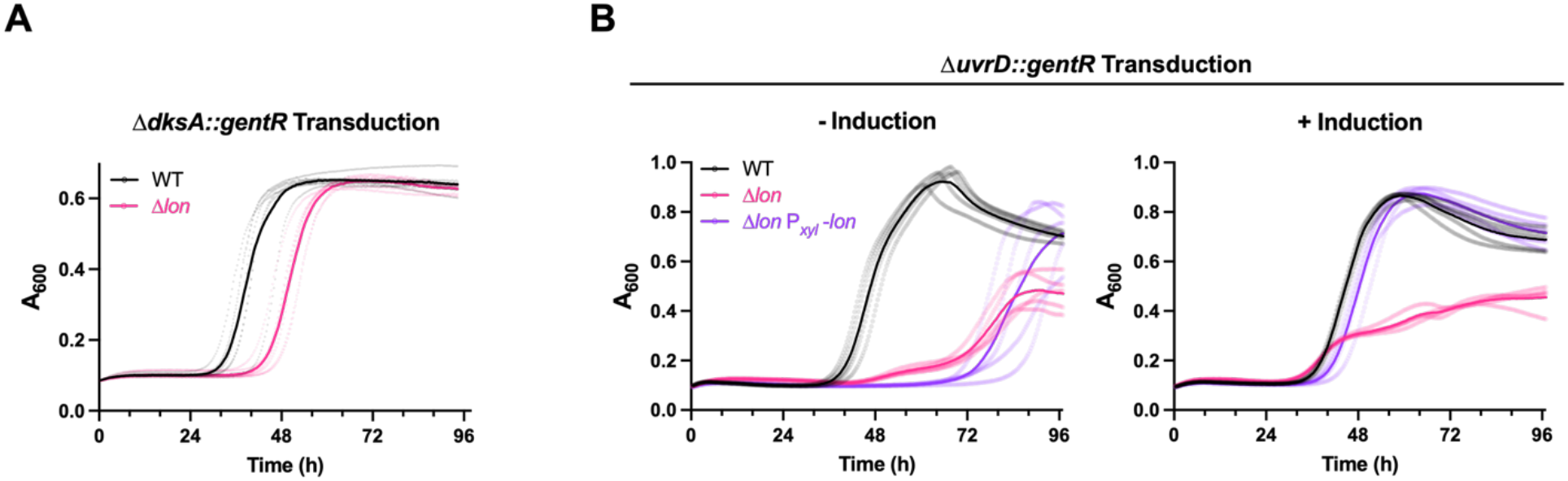
The synthetic lethality is independent of the gentamicin cassette and specific to loss of Lon. **(A)** Growth curves of WT and Δ*lon* cells in liquid PYE containing gentamicin after transduction with Δ*dksA::gent^R^*, in parallel with Δ*uvrD::gentR* transduction, as a control for effects of the gentamicin cassette and the insertion itself. Means of growth curves are shown in solid lines for each strain obtained from three independent experiments (replicate data shown in reduced opacity). **(B)** Growth curves of WT, Δ*lon*, and Δ*lon* complemented with xylose-inducible *lon* (Δ*lon* P*_xyl_* -*lon*) in gentamicin-containing liquid PYE medium after transduction with Δ*uvrD::gent^R^* phage in the absence (0.2% glucose) and presence (0.2% xylose) of the inducer. Means of growth curves are shown in solid lines for each strain obtained from three independent experiments (replicate data shown in reduced opacity).

**Supplementary Figure 2.**
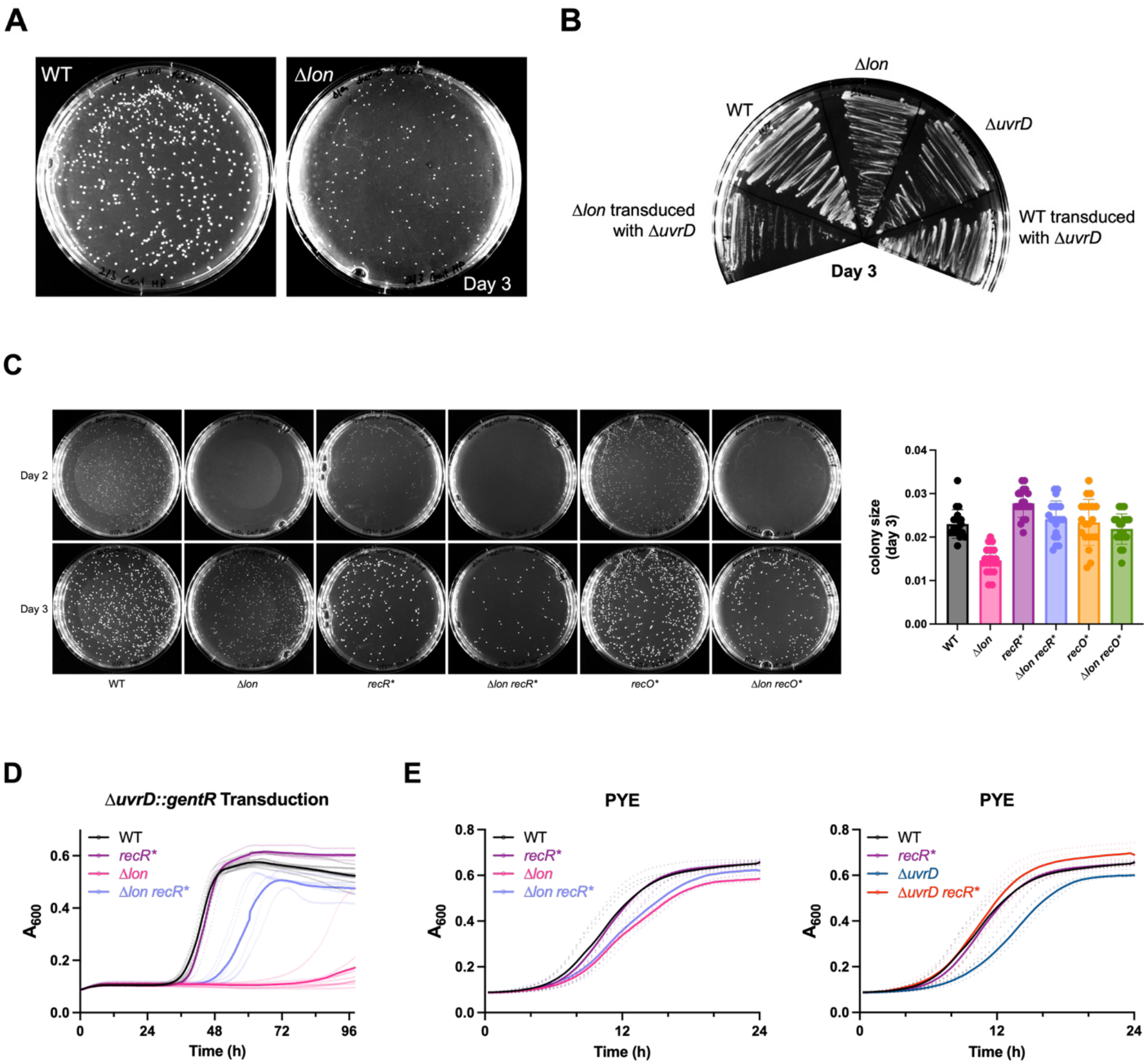
Isolation and validation of *recO* and *recR* suppressors that rescue Δ*lon*Δ*uvrD* synthetic lethality and Δ*uvrD* fitness defects. **(A)** φCr30 phage transduction colonies of Δ*uvrD::gent^R^* into WT and Δ*lon* after three days of growth on gentamicin-containing PYE agar. **(B)** Streaking of colonies, which were selected from φCr30 phage transduction plates at day 3, on PYE-agar together with non-transduced controls. **(C)** φCr30 phage transduction colonies of Δ*uvrD::gent^R^* into WT, Δ*lon*, *recR*\*, Δ*lon recR*\*, *recO*\*, Δ*lon recO*\* cells after two and three days of growth on gentamicin-containing PYE agar. Colonies are absent or difficult to see at day2 in Δ*lon* backgrounds except for suppressor-bearing strains. Experiment was performed at least three times. Sizes of 20 randomly picked colonies from day 3 of growth were quantified (from a single biological replicate). **(D)** Liquid growth curves of WT, *recR*\*, Δ*lon*, and Δ*lon recR*\* cells after φCr30 phage transduction of Δ*uvrD::gent^R^*. Means of growth curves are shown in solid lines for each strain obtained from four independent experiments (replicate data shown in reduced opacity). **(E)** Growth curves of WT, *recR*\*, Δ*lon*, Δ*lon recR*\*, Δ*uvrD*, and Δ*uvrD recR*\* in PYE. Means of growth curves are shown in solid lines for each strain obtained from four independent experiments (replicate data shown in reduced opacity).

**Supplementary Figure 3.**
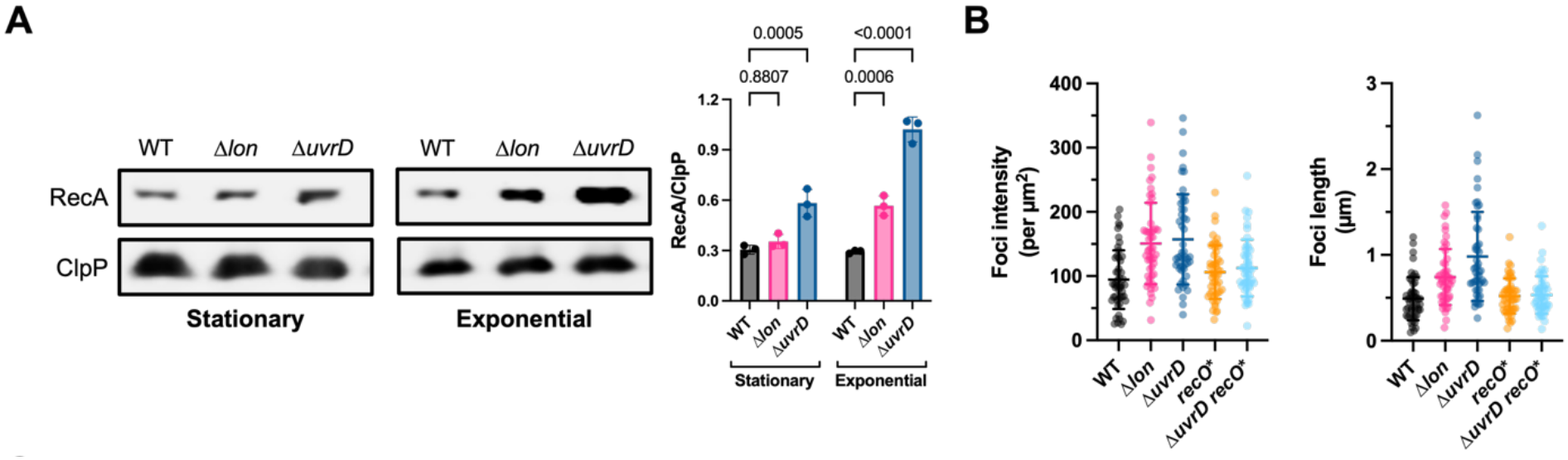
Native RecA levels are increased in Δ*lon* and Δ*uvrD* paralleling with the brighter and longer RecA-YFP foci in these backgrounds. **(A)** Western blot analysis showing the intracellular abundance of RecA in stationary and exponential phase WT, Δ*lon*, and Δ*uvrD* cells. A representative image with the quantification from three biological replicates is shown. Error bars show the standard deviation. ClpP was used as the loading control. Reported p_adj_-values are from Tukey’s multiple comparisons tests. **(B)** A representative distribution of RecA-YFP foci intensity and length from one of three biological replicates shown in Figure 3 (n=50 per strain) is shown to display the within-replicate breadth. Lines represent the means and error bars represent the standard deviation.

**Supplementary Figure 4.**
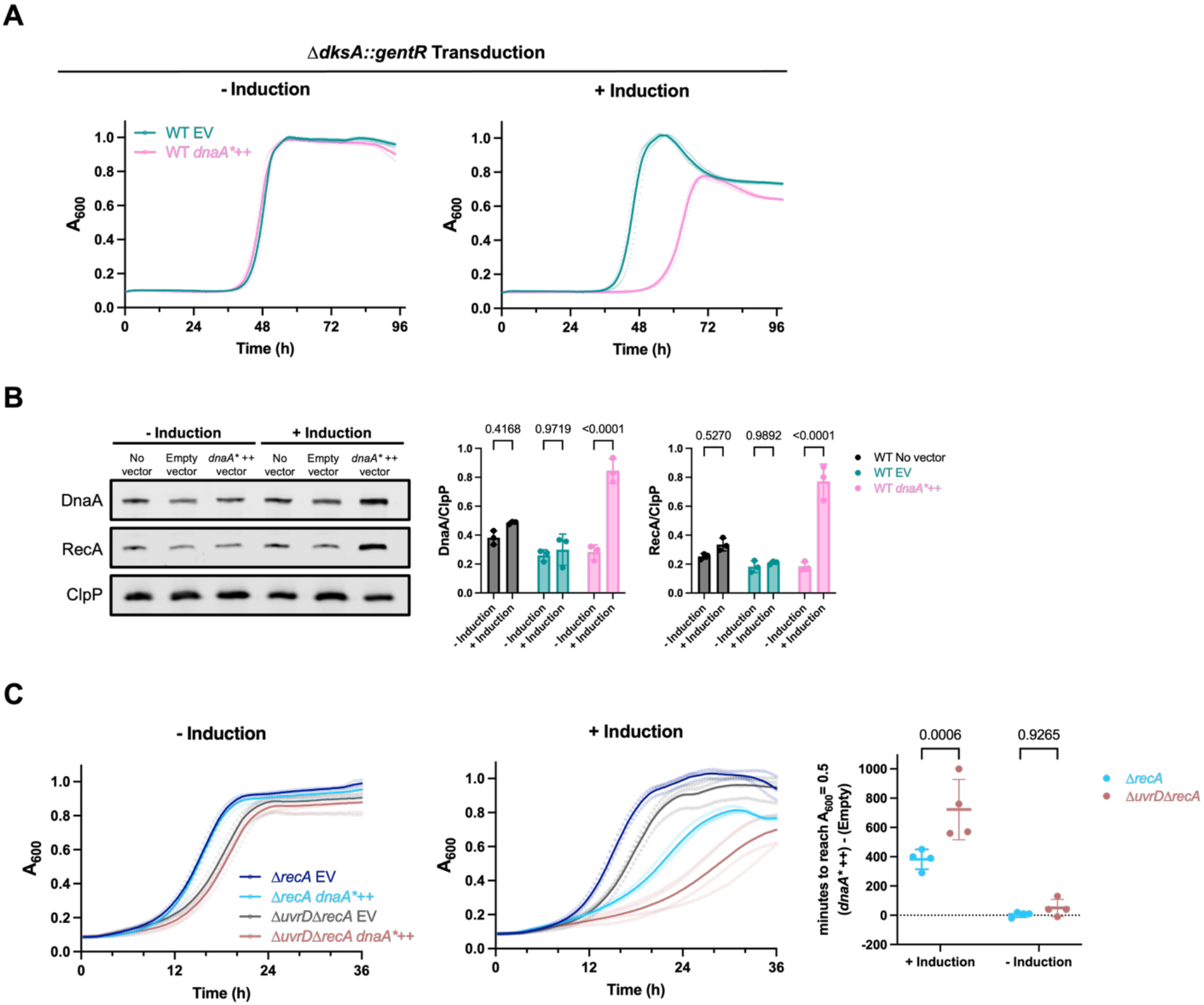
Excess DnaA results in a lethality phenotype specific to the deletion of *uvrD* and an increase in intracellular RecA in wild type cells, but its toxicity is not exclusively RecA-dependent. **(A)** Growth curves of φCr30 phage transduction of Δ*dksA::gent^R^* into WT expressing either the empty pRXMCS-5::*tet^R^* vector (EV) or the pRXMCS-5::*dnaAR357A*::*tet^R^* vector (*dnaA*\*++). Means of growth curves are shown in solid lines for each strain obtained from three independent experiments (replicate data shown in reduced opacity). **(B)** Western blot analysis of DnaA, RecA, and ClpP proteins in WT cells without any vector, and WT cells expressing the empty pRXMCS-5::*tet^R^* vector or pRXMCS-5::*dnaAR357A*::*tet^R^* overexpression vector. The cells that were grown overnight in PYE supplemented with glucose and tetracycline were diluted to OD_600_ of 0.05 in xylose or glucose with antibiotic and grown to exponential phase before harvesting (WT cells lacking any of the pRXMCS-5 vector were used as control and grown without antibiotic). A representative image and quantifications of triplicate experiments are shown with the mean and standard deviation. Reported p_adj_-values are from Tukey’s multiple comparisons tests. **(C)** Growth curves of the Δ*recA* and Δ*uvrD*Δ*recA* cells expressing the empty pRXMCS-5::*tet^R^* vector (EV) or the pRXMCS-5::*dnaAR357A*::*tet^R^* vector (*dnaA*\*++). The experiment was performed in parallel with the experiment in Figure 4C. Means of growth curves are shown in solid lines for each strain obtained from four independent experiments (replicate data shown in reduced opacity). The growth delay in DnaA* expressing cells relative to the empty vector expressing cells at A_600_ of 0.5 was quantified. Reported p_adj_-values are from Tukey’s multiple comparisons tests.

**Supplementary Figure 5.**
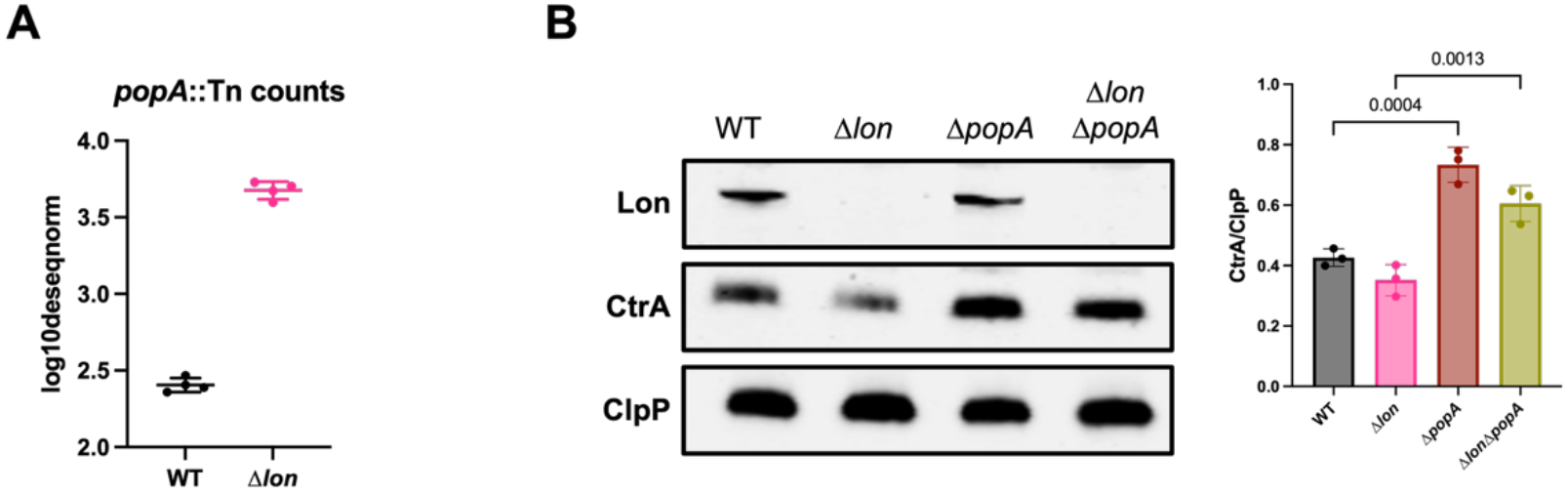
Stabilization of CtrA is well tolerated in cells lacking *lon*. **(A)** *popA* transposon insertion profile in WT and Δ*lon* transposon libraries. Insertion counts are presented as log10 counts per million after batch correction with the mean and standard deviation from four replicates. **(B)** Western blot analysis of CtrA levels in the exponentially growing WT, Δ*lon*, Δ*popA*, and Δ*lon*Δ*popA* cells. A representative image and quantifications of triplicate experiments are shown with the mean and standard deviation. Reported p_adj_-values are from Tukey’s multiple comparisons tests.

**Supplementary Table 1.** Predicted mutations for the Δ*lon*Δ*uvrD* suppressors.

| **Position** | **Mutation** | **Annotation** | **Gene** | **Description** |
|---|---|---|---|---|
| **Suppressor 1 (*recR\**)** |  |  |  |  |
| 284,987 | G→C | A144P (GCC→CCC) | *recR* → | Recombination protein recR |
| 1,039,134 | C→T | G74S (GGC→AGC) | *CCNA_00963* ← | organic hydroperoxide resistance protein |
| 1,992,162 | G→A | G104D (GGC→GAC) | *CCNA_01859* → | TonB-dependent receptor |
| 3,557,572 | A→T | intergenic (+129/-46) | *CCNA_03384* → / → *CCNA_R0190* | LSU ribosomal protein L31P/small non-coding RNA |
| **Suppressor 2 (*recO\**)** |  |  |  |  |
| 1,753,668 | C→T | S79L (TCA→TTA) | *CCNA_01635* → | DNA repair protein recO |
| 1,753,670 | T→C | S80P (TCC→CCC) | *CCNA_01635* → | DNA repair protein recO |
| **Suppressor 3** |  |  |  |  |
| 284,553 | A→G | intergenic (+122/-5) | *CCNA_00269* → / → *recR* | YbaB/EbfC-family DNA-binding protein/Recombination protein recR |
| **Suppressor 4** |  |  |  |  |
| 715,529 | T→C | V200A (GTC→GCC) | *CCNA_00659* → | type I restriction-modification system restriction subunit |
| 1,039,134 | C→T | G74S (GGC→AGC) | *CCNA_00963* ← | organic hydroperoxide resistance protein |

**Supplementary Table 2.** Plasmids used in this study.

| **Plasmids** | **Description/Purpose** | **Source** |
|---|---|---|
| pNTPS138 | Integration vector (*kan*R) with *sacB* counterselection | Lab collection |
| pNTPS138-Δ*recR*::*chlor<sup>R</sup>* | Integrating plasmid for *chlor*-marked deletion of *recR* | This study |
| pNTPS138-Δ*recO*::*chlor<sup>R</sup>* | Integrating plasmid for *chlor*-marked deletion of *recO* | This study |
| pNTPS138-*recRA144P* | Allelic replacement of the *recR* deletion with mutated *recR* sequence | This study |
| pNTPS138-*recOS79LS80P* | Allelic replacement of the *recO* deletion with mutated *recO* sequence | This study |
| pRXMCS-5 | Low-copy plasmid (RK2 origin) for xylose-inducible expression of genes (*tet<sup>R</sup>*) | Lab collection |
| pRXMCS-5-*dnaAR357A* | Xylose-inducible expression of dnaAR357A (*tet<sup>R</sup>*) | Lab collection |
| pBXMCS-6 | Mid-copy plasmid (BBR origin) for xylose-inducible expression of genes (*chlor<sup>R</sup>*) | Lab collection |
| pBXMCS-6-*dnaAR357A* | Xylose-inducible expression of dnaAR357A (*chlor<sup>R</sup>*) | Lab collection |

**Supplementary Table 3.**
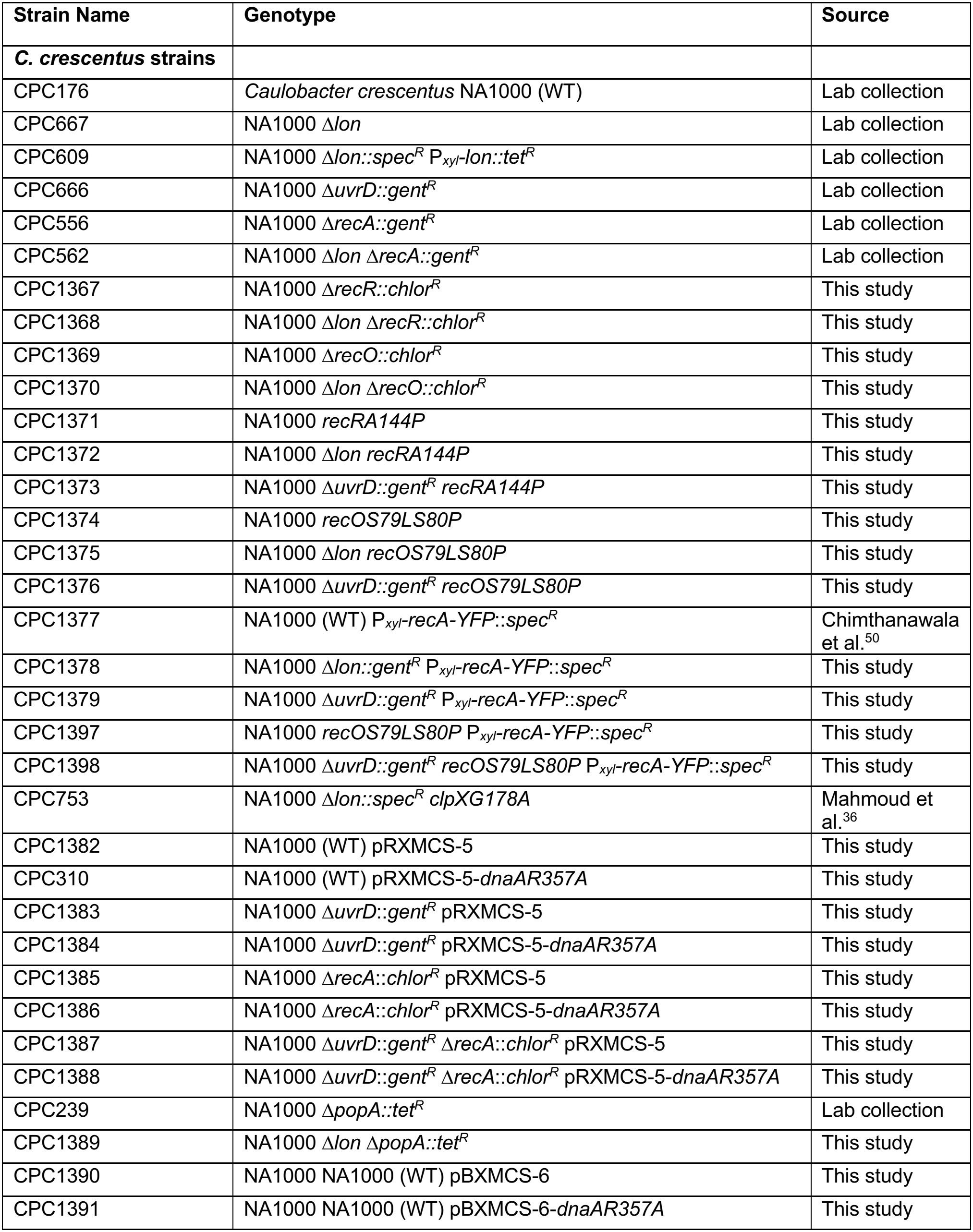
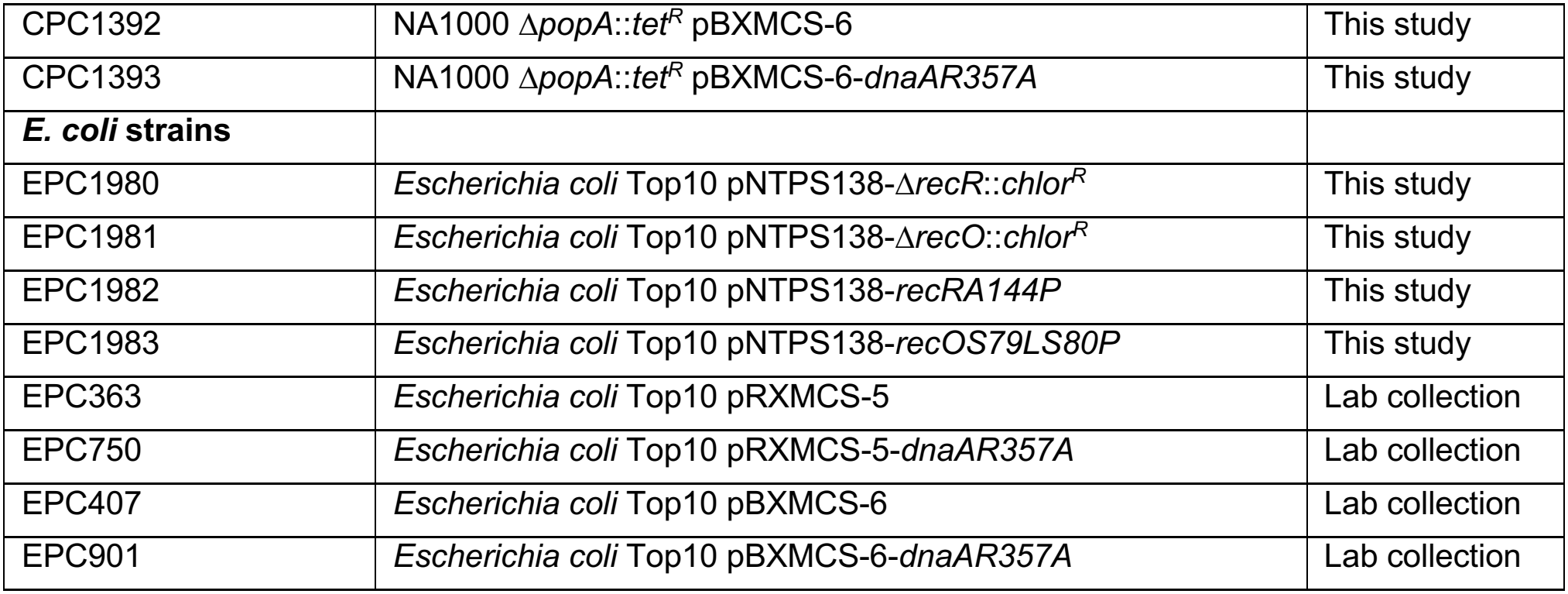
Strains used in this study.

| **Strain Name** | **Genotype** | **Source** |
|---|---|---|
| ***C. crescentus* strains** |  |  |
| CPC176 | *Caulobacter crescentus* NA1000 (WT) | Lab collection |
| CPC667 | NA1000 Δ*lon* | Lab collection |
| CPC609 | NA1000 Δ*lon::spec<sup>R</sup>* P<sub>*xyl*</sub>*-lon::tet<sup>R</sup>* | Lab collection |
| CPC666 | NA1000 Δ*uvrD::gent<sup>R</sup>* | Lab collection |
| CPC556 | NA1000 Δ*recA::gent<sup>R</sup>* | Lab collection |
| CPC562 | NA1000 Δ*lon* Δ*recA::gent<sup>R</sup>* | Lab collection |
| CPC1367 | NA1000 Δ*recR::chlor<sup>R</sup>* | This study |
| CPC1368 | NA1000 Δ*lon* Δ*recR::chlor<sup>R</sup>* | This study |
| CPC1369 | NA1000 Δ*recO::chlor<sup>R</sup>* | This study |
| CPC1370 | NA1000 Δ*lon* Δ*recO::chlor<sup>R</sup>* | This study |
| CPC1371 | NA1000 *recRA144P* | This study |
| CPC1372 | NA1000 Δ*lon recRA144P* | This study |
| CPC1373 | NA1000 Δ*uvrD::gent<sup>R</sup> recRA144P* | This study |
| CPC1374 | NA1000 *recOS79LS80P* | This study |
| CPC1375 | NA1000 Δ*lon recOS79LS80P* | This study |
| CPC1376 | NA1000 Δ*uvrD::gent<sup>R</sup> recOS79LS80P* | This study |
| CPC1377 | NA1000 (WT) P<sub>*xyl*</sub>*-recA-YFP*::*spec<sup>R</sup>* | Chimthanawala et al.<sup>50</sup> |
| CPC1378 | NA1000 Δ*lon::gent<sup>R</sup>* P<sub>*xyl*</sub>*-recA-YFP*::*spec<sup>R</sup>* | This study |
| CPC1379 | NA1000 Δ*uvrD::gent<sup>R</sup>* P<sub>*xyl*</sub>*-recA-YFP*::*spec<sup>R</sup>* | This study |
| CPC1397 | NA1000 *recOS79LS80P* P<sub>*xyl*</sub>*-recA-YFP*::*spec<sup>R</sup>* | This study |
| CPC1398 | NA1000 Δ*uvrD::gent<sup>R</sup> recOS79LS80P* P<sub>*xyl*</sub>*-recA-YFP*::*spec<sup>R</sup>* | This study |
| CPC753 | NA1000 Δ*lon::spec<sup>R</sup> clpXG178A* | Mahmoud et al.<sup>36</sup> |
| CPC1382 | NA1000 (WT) pRXMCS-5 | This study |
| CPC310 | NA1000 (WT) pRXMCS-5-*dnaAR357A* | This study |
| CPC1383 | NA1000 Δ*uvrD*::*gent<sup>R</sup>* pRXMCS-5 | This study |
| CPC1384 | NA1000 Δ*uvrD*::*gent<sup>R</sup>* pRXMCS-5-*dnaAR357A* | This study |
| CPC1385 | NA1000 Δ*recA*::*chlor<sup>R</sup>* pRXMCS-5 | This study |
| CPC1386 | NA1000 Δ*recA*::*chlor<sup>R</sup>* pRXMCS-5-*dnaAR357A* | This study |
| CPC1387 | NA1000 Δ*uvrD*::*gent<sup>R</sup>* Δ*recA*::*chlor<sup>R</sup>* pRXMCS-5 | This study |
| CPC1388 | NA1000 Δ*uvrD*::*gent<sup>R</sup>* Δ*recA*::*chlor<sup>R</sup>* pRXMCS-5-*dnaAR357A* | This study |
| CPC239 | NA1000 Δ*popA::tet<sup>R</sup>* | Lab collection |
| CPC1389 | NA1000 Δ*lon* Δ*popA::tet<sup>R</sup>* | This study |
| CPC1390 | NA1000 NA1000 (WT) pBXMCS-6 | This study |
| CPC1391 | NA1000 NA1000 (WT) pBXMCS-6-*dnaAR357A* | This study |
| CPC1392 | NA1000 Δ*popA*::*tet<sup>R</sup>* pBXMCS-6 | This study |
| CPC1393 | NA1000 Δ*popA*::*tet<sup>R</sup>* pBXMCS-6-*dnaAR357A* | This study |
| ***E. coli* strains** |  |  |
| EPC1980 | *Escherichia coli* Top10 pNTPS138-Δ*recR*::*chlor<sup>R</sup>* | This study |
| EPC1981 | *Escherichia coli* Top10 pNTPS138-Δ*recO*::*chlor<sup>R</sup>* | This study |
| EPC1982 | *Escherichia coli* Top10 pNTPS138-*recRA144P* | This study |
| EPC1983 | *Escherichia coli* Top10 pNTPS138-*recOS79LS80P* | This study |
| EPC363 | *Escherichia coli* Top10 pRXMCS-5 | Lab collection |
| EPC750 | *Escherichia coli* Top10 pRXMCS-5-*dnaAR357A* | Lab collection |
| EPC407 | *Escherichia coli* Top10 pBXMCS-6 | Lab collection |
| EPC901 | *Escherichia coli* Top10 pBXMCS-6-*dnaAR357A* | Lab collection |

## Notes

### Competing Interest Statement

The authors have declared no competing interest.

